# Phylogenomics and Systematics of the Neotropical Genus *Stanhopea* (Orchidaceae)

**DOI:** 10.64898/2026.11.29.769946

**Authors:** Max Mollenhauer, Günter Gerlach, Gudrun Kadereit, Diego F. Morales-Briones

## Abstract

*Stanhopea* is a Neotropical orchid genus whose species are well known for their conspicuous, strongly scented flowers. The current infrageneric classification is based exclusively on morphological characters and recognizes three subgenera, with subgenus *Stanhopea* further divided into five sections. To test whether this classification represents evolutionary units, we sampled 51 accepted species and three putative natural hybrids across all subgenera and sections. We inferred a robust phylogeny from 755 nuclear orthologs using target enrichment data and examined gene tree discordance and potential hybridization. We identified eleven well-supported clades. Our results broadly support recognition of three subgenera with revised circumscriptions but do not support the current sectional classification. Despite generally high node support, concordance analyses revealed extensive gene tree discordance consistent with widespread incomplete lineage sorting. Network analyses also suggested historical hybridization within and between clades. Relationships within the ‘Wardii’ clade remained poorly resolved, and several of its species were not recovered as monophyletic, highlighting uncertainties in species delimitation. Our new phylogenetic framework provides a basis for revising the infrageneric classification and reassessing species boundaries using molecular, morphological, and ecological evidence.

## Introduction

Orchidaceae Juss. is among the most diverse angiosperm families, comprising up to 31,480 species across 758 genera (World Flora Online 2025), representing around 10% of all flowering plants (Christenhusz and Byng 2016; Govaerts et al. 2021). The family’s remarkable diversity is particularly evident in its floral morphology (Curry et al. 1991; De 2020; Lagou et al. 2024). Most orchids are animal-pollinated (Schiestl and Schlüter 2009; Ackerman et al. 2023) and use complex visual, tactile, and olfactory clues to lure their pollinators (e.g., Gerlach and Schill 1991; Johnson and Bond 1994; Caballero-Villalobos et al. 2017; Artuso et al. 2026; Chazalon et al. 2026), but often these clues are deceptive. The natural diversity of Orchidaceae and their popularity among horticulturalists and botanists have made them one of the most taxonomically challenging plant families, as artificial hybrids and subtle morphological variants may have been described as distinct species, potentially inflating estimates of species diversity.

A genus with a particularly complex taxonomic history is *Stanhopea* J.Frost ex Hook. The diversity of *Stanhopea* has been much debated, with estimates ranging from 51 (Gerlach 1999) to 78 species (POWO 2025). This complexity is further compounded by recent species descriptions (Archila Morales et al. 2014, 2015; Archila Morales and Chiron 2020) followed by a subsequent revision (Gerlach 2023). As a result, more than 500 species names were published throughout its taxonomic history (Dodson and Frymire 1961; POWO 2025).

*Stanhopea* taxa occur at altitudes between 0 and 2200 m in (seasonally) humid rainforests throughout the Neotropics, distributed from northern Mexico to northern Argentina (including the island of Trinidad). Additionally, a few species thrive in cloud forests along the Brazilian Atlantic coast (Gerlach 1999; Jenny 2010). Most species are epiphytes (rarely lithophytic or terrestrial on steep slopes) and have enlarged ovate pseudobulbs, each carrying a simple, elliptic, petiolate leaf. The heavy inflorescence hangs freely and remains accessible to pollinators, a feature essential to the pollination system in *Stanhopea*. Each inflorescence usually carries 1–8, rarely up to 15 flowers, which are pedicellate and concealed by multiple floral bracts. Individual flowers are large and conspicuous, composed of three large sepals and three slightly smaller petals, the lower of which is modified into a fleshy lip (labellum). The labellum is adnate to the base of the column (gynostemium) and usually divided into three parts: the hypochile at the base, mesochile (often with elongated horns) in the middle, and a flattened epichile at the tip (Fig. 1). The elongated gynostemium bears the terminal anther, including a pollinarium composed of two pollinia, associated with a conspicuous stipe and a triangular viscidium (Gerlach 1999; Jenny 2010).

**FIG. 1:**
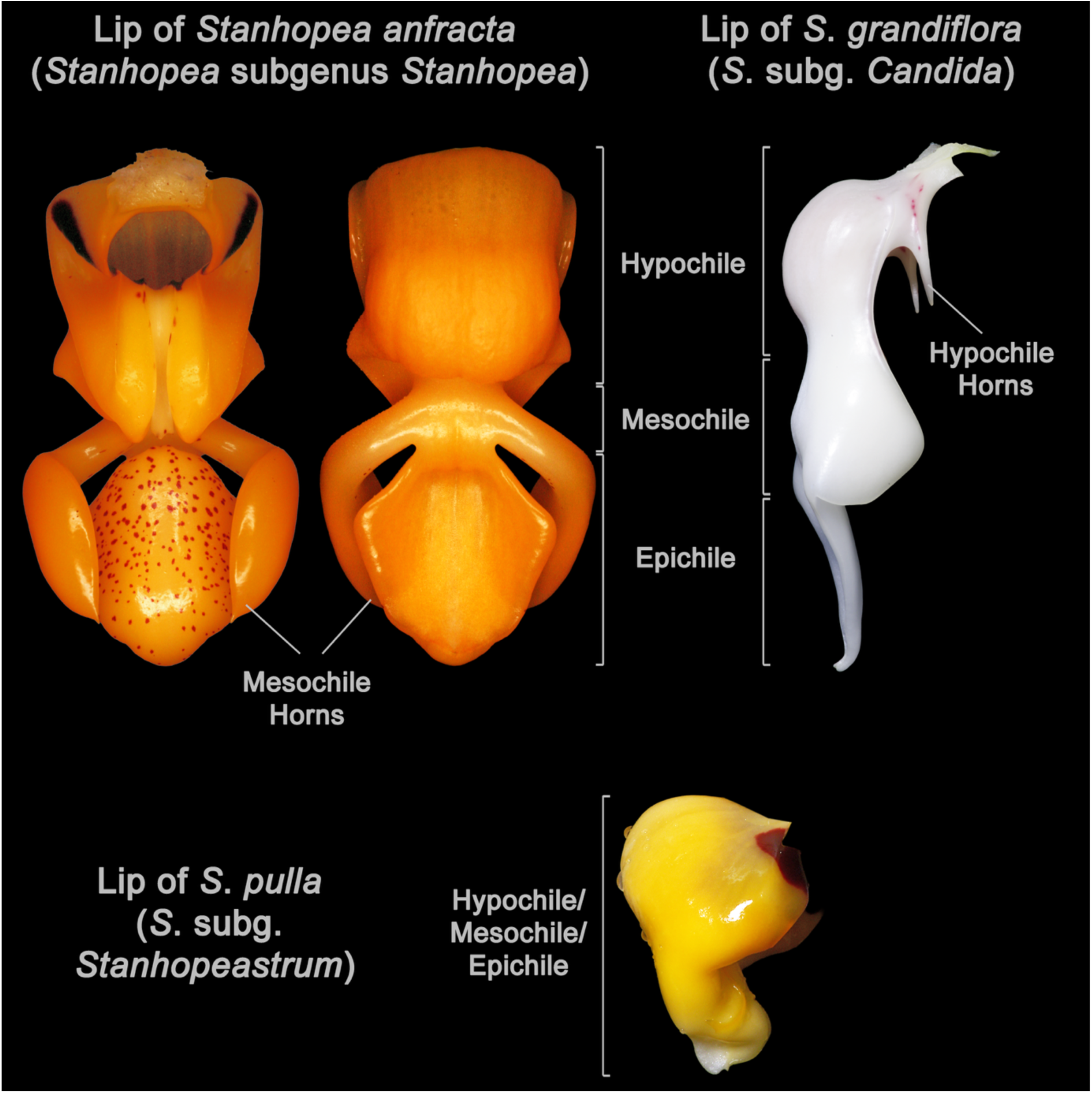
Comparative lip (labellum) morphology among the subgenera of *Stanhopea* recognized by Gerlach (1999): subg. *Stanhopea*, subg. *Candida*, and subg. *Stanhopeastrum*. The two images at the top left show the lip of *S*. *anfracta* in ventral (left) and dorsal (right) views. The top-right and lower images show the lips of *S*. *grandiflora* and *S*. *pulla*, respectively, both in lateral view. Photos are not to scale. Photo Credits: Günter Gerlach.

Species of *Stanhopea* are distinguished mainly by labellum morphology and are indistinguishable without flowers (Gerlach 1999; Jenny 2010). Additionally, flower coloration can vary widely within and among species in response to environmental conditions (Dodson and Frymire 1961). *Stanhopea* flowers are known for their intense scent, produced by floral osmophores within the labellum cavity (Curry et al. 1991; Jenny 2010). The fragrance attracts male euglossine bees, members of the large Neotropical tribe Euglossini, and serves as a floral reward, used for their reproduction (Gerlach 1999; Jenny 2010). *Stanhopea* exhibits a species-specific pollination system, in which the bee must become stuck between the column and epichile to pick up the pollinarium (Gerlach 2014). While euglossine bees pollinate all *Stanhopea* species, the bee species is often unknown. *Stanhopea* flowers are usually short-lived, lasting only three to six days, likely due to the high energetic costs associated with maintaining their strong visual and olfactory signals (Jenny 2010). This further emphasizes the importance of *Stanhopea’s* pollinator attractants, as flowers must be discovered and successfully pollinated within this short time frame. It is hypothesized that these interactions drove a relatively recent radiation in the genus mediated by shifts in pollinator availability (Dodson and Frymire 1961; Gerlach 1999; Jenny 2010).

The complex, three-dimensional floral morphology and short, infrequent flowering periods have made *Stanhopea* a particularly challenging subject to study so far (Dodson and Frymire 1961; Jenny 2010). The flowers also do not preserve well as herbarium material because their fleshy three-dimensional structures become compressed and destroyed (Dodson and Frymire 1961). Consequently, flowers were sometimes stored in spirit collections to preserve their morphology (Table S1; Hodge 1947), although this removes color (Granget et al. 2022), another clue for species identification (Gerlach 1999; Jenny 2010).

Some species of *Stanhopea* seem well-defined, while others appear highly variable among and within populations (Dodson and Frymire 1961). Therefore, disentangling species- and population-level variability is sometimes difficult, which likely contributed to the genus’s complexity. Yet, much of the natural variation in *Stanhopea* remains a mystery. It will be essential to examine whether variations in floral morphology represent distinct species or merely reflect extreme variability within a few species.

*Stanhopea* was formally described in 1829, with *S. insignis* J.Frost ex Hook. selected as the type species (Curtis and Hooker 1829). Species now assigned to *Stanhopea* had previously been classified in other genera, including *Anguloa* Ruiz and Pav. and *Ceratochilus* Lindl. ex G.Lodd. (Table 1). The original classification relied on a limited set of morphological characters, including bract position, the presence or absence of mesochile horns, and epichile integrity (Lindley 1852). Developed from observations of fewer than half of the currently accepted species, the system appears inapplicable to the genus’s present diversity.

**TABLE 1:** Taxonomic treatments of *Stanhopea* J.Frost ex Hook., in chronological order from the oldest (top) to the most recent (bottom).

| **Author (Year)** | **Subgroup Name** | **Rank** | **No. of Species** | **Representative Species\*** | **Notes/Taxonomic changes** |
|---|---|---|---|---|---|
| Lindley (1852) | *Densiflora* | Section | 3 | *S. bucephalus* (syn. of *S. oculata*), *S. insignis* | Original classification |
|  | *Ecornuta* | Section | 4 | *S. ecornuta*, *S. grandiflora* |  |
|  | *Laxiflora* | Section | 7 | *S. graveolens*, *S. ruckeri*, *S. wardii* |  |
|  | *Tridentata* | Section | 6 | *S. saccata*, *S. tigrina*, *S. tricornis* |  |
| Reichenbach (1858) | *Eburneae* | Subgenus | 2 | *S. cirrhata*, *S. eburnea* (syn. of *S. grandiflora*) | New system with no correspondence to the sectional classification of Lindley (1852) |
|  | *Genuinae* | Subgenus | 20 | *S. connata*, *S. graveolens*, *S. ruckeri*, *S. wardii* |  |
|  | *Stanhopeastrum* | Subgenus | 2 | *S. calceolus* (syn. of *S. ecornuta*), *S. ecornuta* | New subgenus, based on two species that were considered distinct in 1858 but are currently treated as conspecific. |
| Pfitzer (1889)** | *Stanhopeastrum* | Genus | 1 | *S. ecornutum* | Accepted at generic rank |
|  | *Eburneae* | Section | 1 | *S. eburnea* (syn. of *S. grandiflora*) | Changed from subgenus to section; retained as a direct subdivision of the genus |
|  | *Graveolentes* | Section | 2 | *S. graveolens*, *S. wardii* | New section for two species formerly placed in subg. *Genuinae* |
|  | *Insignes* | Section | 2 | *S. insignis, S. tigrina* | New section for two species formerly placed in subg. *Genuinae* |
|  | *Martianae* | Section | 1 | *S. martiana* | New section for a species formerly placed in subg. *Genuinae* |
|  | *Oculatae* | Section | 1 | *S. oculata* | New section for a species formerly placed in subg. *Genuinae* |
|  | *Quadricornes* | Section | 1 | *S. quadricornis* | New section for a species formerly placed in subg. *Genuinae* |
| Gerlach (1999)*** | *Candida* | Subgenus | 3 | *S. candida*, *S. grandiflora*, *S. reichenbachiana* | New subgenus comprising three species previously listed without classification (Dodson and Frymire 1961) |
|  | *Stanhopeastrum* | Subgenus | 5 | *S. ecornuta*, *S. pulla* | Reduced to subgeneric rank |
|  | *Stanhopea* | Subgenus | 43 | — | Subgenus comprising five sections (see below) |
|  | *Connata* | Section | 1 | *S. connata* | New section based on a species previously listed without classification (Dodson and Frymire 1961) |
|  | *Saccata* | Section | 8 | *S. radiosa*, *S. saccata*, *S. tigrina* | New section comprising five species from the previous *Insignis* complex, one "obscure" species (Dodson and Frymire 1961), and two additional species |
|  | *Stanhopea* | Section | 2 | *S. insignis*, *S. napoensis* | New section comprising one species from the previous *Insignis* complex (Dodson and Frymire 1961) and one additional species |
|  | *Tricornis* | Section | 1 | *S. tricornis* | New section based on a species previously listed without classification (Dodson and Frymire 1961) |
|  | *Wardii* | Section | 31 | *S. costaricensis*, *S. ruckeri*, *S. wardii*, *S. whittenii* | New section comprising one species from the *Insignis* complex, 11 from the *Oculata* complex, 10 classified as “too poorly known to place” (Dodson and Frymire 1961), and nine additional species |
| Szlachetko (2007) | *Gerlachia* | Genus | 1 | *G. tricornis* | Section *Tricornis* (Gerlach 1999) elevated to generic rank |
|  | *Stanhopeastrum* | Genus | 5 | *S. ecornutum*, *S. pullum* | Reinstated at generic rank |
|  | *Tadeastrum* | Genus | 3 | *T. candidum*, *T. grandiflorum, T. reichenbachianum* | New genus comprising three species formerly included in subg. *Candida* (Gerlach 1999) |
|  | *Stanhopea* | Genus | Not specified | Not specified | Did not mention how to treat the remaining species |

\* Where a historical name is now treated as a synonym, its accepted name is provided in parentheses.
\*\* Placement of the remaining species described by previous authors was not specified.
\*\*\* *S.* × *quadricornis* was considered to be a natural hybrid between *S. grandiflora* and *S. wardii* (Gerlach 1999).

An alternative classification published by Reichenbach (1858) recognized three subgenera: *Stanhopeastrum* Rchb.f., *Eburneae* Rchb.f., and *Genuinae* Rchb.f. These subdivisions did not correspond to those of Lindley (1852). The classification was based primarily on the division of the labellum into one, two, or three regions (hypochile, mesochile, and epichile; Reichenbach 1858), a criterion still in use today (Gerlach 1999, 2023; Jenny 2010). Subgenus *Stanhopeastrum* also remains in use (Gerlach 1999, 2023). Although it included few species, this treatment provided the first applicable subgeneric classification and formed the basis for subsequent revisions of the genus.

A further subdivision of *Stanhopea*, published by Pfitzer (1889), was based on 20 species. *Stanhopeastrum* was recognized at generic rank, and the remaining subgenera recognized in Reichenbach (1858) were treated as sections. Six sections were accepted, four of which were monotypic: *Eburneae* Pfitzer, *Martianae* Pfitzer, *Oculatae* Pfitzer, and *Quadricornes* Pfitzer. The other two sections, *Graveolentes* Pfitzer and *Insignes* Pfitzer, each comprised two species. The placement of the remaining species was not specified. Most sections were based on species formerly assigned to subg. *Genuinae*, whereas sect. *Eburneae* was derived from subg. *Eburneae* (Table 1; Pfitzer 1889).

A framework for future taxonomic revisions of *Stanhopea* was developed by Dodson and Frymire (1961), although the available data was considered insufficient for a comprehensive treatment. *Embreea* Dodson was described in 1980 based on *E. rodigasiana* (Claes ex Cogn.) Dodson, previously classified as *S. rodigasiana* Claes ex Cogn. (Dodson 1980).

A new treatment based on 51 species was described by Gerlach (1999). It reinstated *Stanhopeastrum* at the subgeneric rank, as proposed by Reichenbach (1858), and recognized subg. *Candida* G.Gerlach and subg. *Stanhopea*. Subgenus *Stanhopea* was further divided into five sections: *Stanhopea*, *Saccata* G.Gerlach, *Connata* G.Gerlach, *Tricornis* G.Gerlach, and *Wardii* G.Gerlach (Fig. 2; Table 1; Gerlach 1999).

**FIG. 2:**
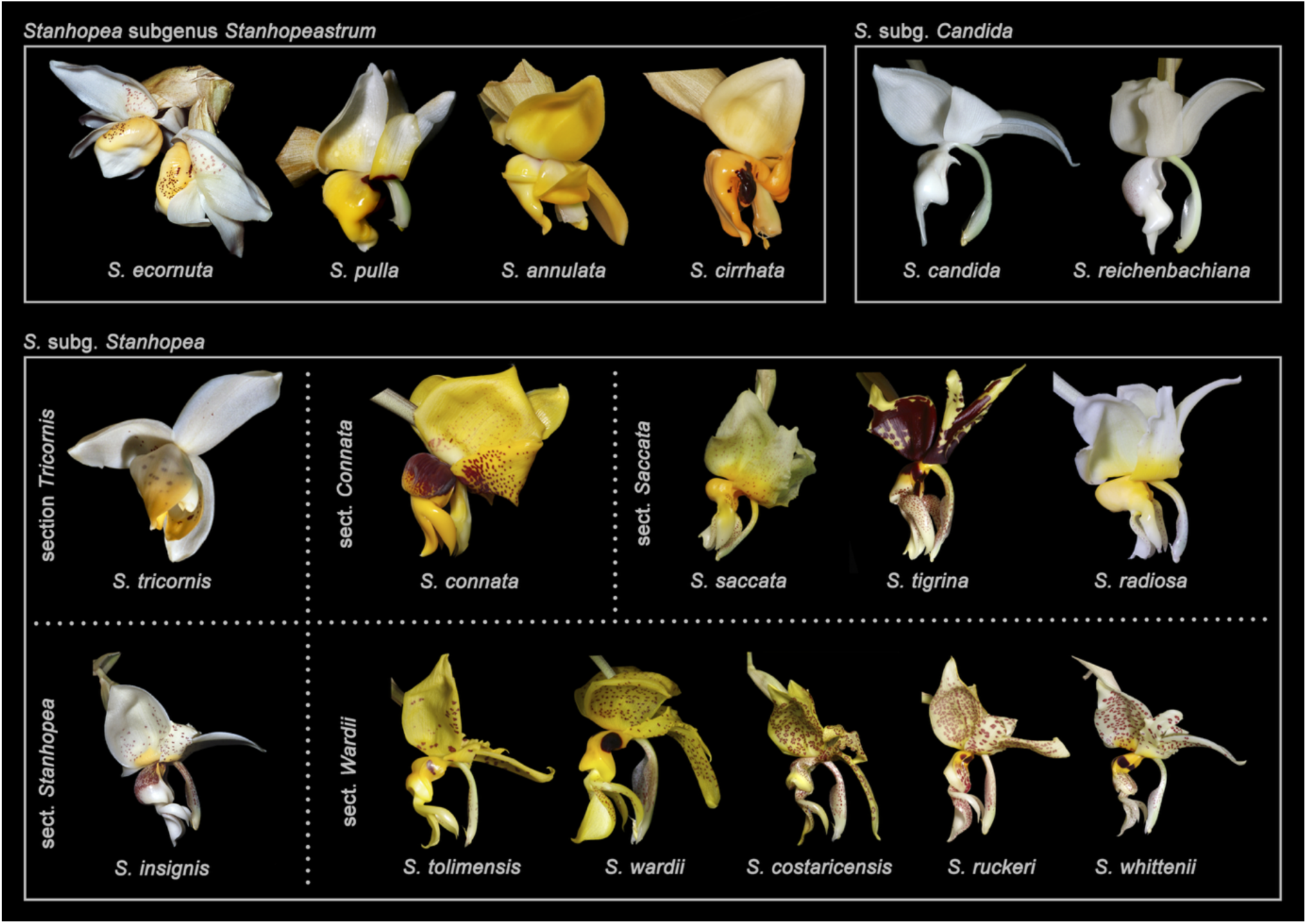
Infrageneric classification of *Stanhopea* following Gerlach (1999). The upper-left and upper-right panels show four selected species from subg. *Stanhopeastrum* and two of subg. *Candida*, respectively. The lower panel shows subg. *Stanhopea* and its five distinct sections, separated by dotted lines: *Tricornis*, *Connata*, *Saccata*, *Stanhopea,* and *Wardii*. Sections *Tricornis* and *Connata* are monotypic. Sections *Saccata, Stanhopea*, and *Wardii* are represented by three, one, and five selected species, respectively. Photos are not to scale. Photo Credits: Günter Gerlach.

In the most recent treatment, Szlachetko (2007) elevated subg. *Stanhopeastrum* to the genus level again and introduced two distinct genera: *Gerlachia* Szlach. based on sect. *Tricornis*, and *Tadeastrum* Szlach. based on subg. *Candida* (Szlachetko 2007). No intrageneric classification was provided for *Stanhopea* as circumscribed in this treatment (Table 1; Szlachetko 2007). Subsequent revisions largely followed the classification proposed by Gerlach (1999; e.g., Jenny 2010; Gerlach 2023).

Since 2007, several new species of *Stanhopea* have been described, particularly from Guatemala (Archila Morales et al. 2014, 2015; Archila Morales and Chiron 2020). Most were subsequently synonymized with previously recognized species. For example, *S*. *cephalopoda* Archila, Pérez-García, Chiron & Szlach., *S*. *javieri* Archila, Pérez-García, Chiron & Szlach., *S*. *oscarrodrigoi* Archila, Pérez-García, Chiron & Szlach., *S*. *rubromaculata* Archila, Pérez-García, Chiron & Szlach. and *S*. *xanthoviridea* Archila, Pérez-García, Chiron & Szlach. were all placed under the synonymy of *S*. *costaricensis* Rchb.f. (Gerlach 2023). Although these descriptions emphasize the diversity of *Stanhopea* in Guatemala, the reported differences may reflect intraspecific morphological variation (Dodson and Frymire 1961). Nevertheless, considerable disagreement persists regarding the infrageneric classification of *Stanhopea*.

The infrageneric classification proposed by Gerlach (1999) was based solely on morphological characters, particularly those of the labellum. The division of the labellum into epichile, mesochile, and hypochile (Fig. 1) is characteristic for most *Stanhopea* species but is absent in subg. *Stanhopeastrum*. Species of subg. *Candida* lack large mesochile horns, although *S. candida* Barb.Rodr. and *S. grandiflora* (Lodd.) Lindl. bear horns at the base of the hypochile. Otherwise, large mesochile horns are the characteristic feature of subg. *Stanhopea* (Figs. 1, 2; Gerlach 1999).

Subgenus *Stanhopea* comprises five sections: *Connata*, *Saccata*, *Stanhopea, Tricornis*, and *Wardii*. The monotypic sect. *Tricornis* is characterized by two forward-pointing petals that form a tube-like structure with the labellum, a feature unique within the genus, making *S*. *tricornis* Lindl. readily identifiable (Fig. 2). Section *Connata* is characterized by a hypochile basally connate with the gynostemium. Section *Saccata* has a trilobate epichile and mesochile horns that are as long as the labellum. Sections *Stanhopea* and *Wardii* can usually be separated by the shape of their hypochile. The hypochile is hemispherical in sect. *Stanhopea* and usually differs in shape in sect. *Wardii* (Fig. 2). Within these subgenera and sections, species can usually be identified by differences in labellum morphology and, rarely, by the presence or absence of eye-spots (e.g., in sect. *Saccata*; Gerlach 1999).

Three molecular phylogenetic analyses of the genus have been published, all based on ITS data. An analysis focused on the subtribes Stanhopeinae and Coeliopsidinae and included 16 *Stanhopea* species representing all three subgenera and sections *Saccata*, *Tricornis,* and *Wardii*. Bootstrap support was generally low but exceeded 75% for a clade comprising subg. *Candida* and subg. *Stanhopeastrum* and another corresponding to subg. *Stanhopea* (Gerlach 1999). Another analysis by Williams and Whitten (1999), including 23 *Stanhopea* species, recovered several polytomies, with a backbone topology broadly consistent with that of the 16-species analysis by Gerlach (1999). A third analysis included 25 taxa and used ITS data from the 23-species study (Williams and Whitten 1999; Jenny 2010).

These analyses differed in taxon sampling but recovered broadly similar topologies, with generally low support, particularly for shallow nodes within the genus (Gerlach 1999; Williams and Whitten 1999; Jenny 2010). Although they recovered *Stanhopea* as monophyletic and broadly corresponded to the 1999 subgeneric classification, they did not provide robust support for subgeneric boundaries. Discrepancies in the placement of certain species, including *S. tricornis* and *S. tigrina* Bateman ex Lindl., also raise questions about the applicability of this classification (Gerlach 1999; Williams and Whitten 1999; Jenny 2010).

To test whether subgenera and sections recognized in the Gerlach (1999) classification represent evolutionary units, we present a phylogeny of *Stanhopea* with broad species sampling, examine phylogenetic discordance, and investigate potential hybridization. We used mostly leaf samples collected from the living collection of the Botanical Garden Munich-Nymphenburg (BGM) and generated target enrichment data for up to 950 nuclear loci using the Orchidaceae963 bait set (Eserman et al. 2021).

## Materials and Methods

### Taxon Sampling

In total, we included 71 *Stanhopea* specimens representing 51 species (∼80% of the species accepted here [see Table 2]), as well as three putative natural hybrids, representing all current subgenera and sections from Gerlach 1999 (Tables S1, S2). We collected leaf tissue of 64 *Stanhopea* specimens, representing 44 species and three putative natural hybrids, cultivated in the greenhouses of the Botanical Garden Munich-Nymphenburg (BGM). Likewise, we collected leaf tissue from representatives of closely related genera, *Cirrhaea dependens* (G.Lodd.) G.Don, *Embreea herrenhusana* (Jenny) Jenny, *Lueddemannia pescatorei* (Lindl.) Linden & Rchb.f., and *Sievekingia fimbriata* Rchb.f. (all Stanhopeinae), as well as *Coeliopsis hyacinthosma* Rchb.f. (Coeliopsidinae) and *Anguloa brevilabris* Rolfe (Maxillariinae). The leaf tissues were immediately dried in silica gel. Additionally, we sampled leaf tissue from six herbarium specimens representing six species that were not available from the living collection. We obtained these from the Bavarian State Collection for Botany (BSM-SNSB; Herb. acronym M). No collecting permits were required for this study. We additionally included a transcriptome of *S. tricornis* from Zhang et al. (2023), bringing the total to 71 *Stanhopea* specimens (Tables S1, S2). Our sampling included six species that were described after the taxonomic treatment of Gerlach (1999): *S*. *confusa* G.Gerlach & Beeche, *S*. *dodsoniana* Salazar & Soto Arenas, *S*. *greeri* Jenny, *S*. *marizaiana* Jenny, *S*. *nicaraguensis* G.Gerlach, and *S*. *tolimensis* G.Gerlach. We also included a more recently described putative natural hybrid (*S*. × *fowlieana* Jenny), and species (*S*. *bueraremensis* Campacci & Marçal) not yet included in any infrageneric classification.

**TABLE 2:** Preliminary infrageneric classification of 62 *Stanhopea* species based on our phylogenetic analyses. Accepted names follow Gerlach (1999, 2023, pers. comm.), Jenny (2010), and POWO (2025). Published floral fragrance and bee records are from Friese (1899), Dressler (1968), Dodson (1975), Braga (1976), Williams and Whitten (1983, 1999), Whitten and Williams (1992), Ramírez et al. (2002), Hágsater and Soto Arenas (2003), Reis et al. (2004), Damon and Salas-Roblero (2007), Pansarin and Amaral (2009), Gerlach (2010), Jenny (2010), and Liu et al. (2024). G. Gerlach provided unpublished fragrance data for ‘Jenischiana’, ‘Maculosa’, and ‘Stanhopeastrum’ and observed bee behavior in ‘Stanhopeastrum’ and pollination of *S. marizaiana* in ‘Insignis’. Geographic abbreviations are ARG (Argentina), BEL (Belize), BOL (Bolivia), BRA (Brazil), COL (Colombia), CRI (Costa Rica), ECU (Ecuador), ELS (El Salvador), FGU (French Guiana), GUA (Guatemala), GUY (Guyana), HON (Honduras), MEX (Mexico), NIC (Nicaragua), PAN (Panama), PER (Peru), SUR (Suriname), TRI (Trinidad), and VEN (Venezuela).

| **Clade name** | **Main characteristics** | **Distribution** | **Species** |
|---|---|---|---|
| Candida (including subg. *Candida*) | Widespread in South American lowland rainforests, with the highest diversity in Colombia and Venezuela; flowers usually white; lip differentiated into hypochile, mesochile, and epichile; small mesochile horns and an additional pair of hypochile horns; the predominant fragrance compound is methyl salicylate in *S. candida* and benzyl acetate in *S. grandiflora*, *S. reichenbachiana*, and *S. tricornis*; commonly pollinated by *Eulaema* bee species. | BOL, BRA, COL, ECU, FGU, GUY, PER, SUR, TRI, VEN | *S. candida*, *S. grandiflora*, *S. quadricornis*, *S. reichenbachiana*\*, *S. tricornis* |
| Connata | Distributed between Panama and northern Peru; morphologically distinct, particularly *S. connata*; one to four flowers per inflorescence; petals upright; eye-spots often absent; column and lip long, except in *S. connata*; lip differentiated into hypochile, mesochile, and epichile; epichile elliptic and mesochile horns long and curved, except *S. connata*; *S. connata* characterized by a compact, short lip and column, broad, bent mesochile horns, and a hypochile connate with the column at its base; *S. napoensis* characterized by a hemispherical hypochile; floral fragrance components of *S. connata* include monoterpenes, sesquiterpene hydrocarbons, esters, and indole; the main fragrance components of *S. napoensis* are p-cresol (53.9%) and indole (36.5%); a reported pollinator is *Eulaema speciosa* for *S. connata*. | COL, ECU, PAN, PER | *S. connata*, *S. haseloffiana*, *S. maduroi*, *S. moliana* Rolfe\*, *S. napoensis, S. platyceras* Rchb.f.\* |
| Gibbosa | Distributed in Mesoamerica and South America, from Nicaragua to Bolivia, with the highest diversity in Colombia; morphologically variable; flowers mostly yellow, sometimes white or cream, often with numerous small red spots; eye-spot often present; column and lip long; lip differentiated into hypochile, mesochile, and epichile; mesochile horns long and curved; epichile elliptic; mesochile and epichile relatively compact; eucalyptol predominates in *S. florida*, *S. nigripes*, and *S. pozoi*, whereas ipsdienol and myrcene are the main fragrance components of *S. anfracta* and *S. peruviana*; pollinators are poorly documented; available records include *Euglossa* and *Eulaema* species. | BOL, COL, CRI, ECU, NIC, PAN, PER | *S. anfracta*, *S. florida*, *S. gibbosa*, *S. nigripes*, *S. ospinae*, *S. peruviana* Rolfe\*, *S. posadae*, *S. pozoi* Dodson & D.E.Benn.\*, *S. shuttleworthii*, *S. stevensonii*, *S. tolimensis* |
| Insignis | Distributed in Peru (*S. deltoidea* and *S. marizaiana*) and Brazil (*S. bueraremensis*, *S. insignis*, *S. lietzei*); Brazilian species occur in the Atlantic Forest, including coastal vegetation, semideciduous forest, and gallery forest; Peruvian species occur in Andean regions; flowers yellow, cream, or white with numerous small red spots; eye-spots occasionally present; column and lip long; lip differentiated into hypochile, mesochile, and epichile; mesochile horns long and curved; epichile elliptic; documented fragrance components include indole, linalool, and benzyl benzoate in *S. lietzei*, and predominantly benzyl alcohol in *S. insignis*; *S. insignis* pollinated by *Eufriesea purpurata*, *S. lietzei* by *Eufriesea pulchra*, and *S. marizaiana* by *Eufriesea violascens*; pollinators of the remaining species unknown. | BRA, PER | *S. bueraremensis*, *S. deltoidea*, *S. insignis*, *S. lietzei*, *S. marizaiana* |
| Jenischiana | Distributed along the western Andean slopes, with the highest diversity in Ecuador; occur in coastal to montane forests; flowers yellow or white, with few red spots; small eye-spot often present; column and lip long; lip differentiated into hypochile, mesochile, and epichile; mesochile horns long and curved; epichile elliptic; hypochile deep; methyl (*E*)-cinnamate dominates the fragrance of all three species; small amounts of methyl (*Z*)-cinnamate are also reported in *S. frymirei* and *S. jenischiana*; all species pollinated by *Eulaema bomboides*. | COL, ECU, PER, VEN | *S. embreei*, *S. frymirei*, *S. jenischiana* |
| Maculosa | Mainly distributed at high elevations in southern Mexico, although *S. maculosa* extends further north; flowers white, cream, or yellow with dark lip base and numerous small red spots; column and lip long; lip differentiated into hypochile, mesochile, and epichile; mesochile horns long and curved; eye-spots absent; epichile trilobate and flat; main fragrance components include monoterpenes (primarily eucalyptol) and esters ((*E*)-cinnamyl acetate and phenylethyl acetate); *Eufriesea caerulescens* is a reported pollinator of both *S. hernandezii* and *S. maculosa*; pollinators of the other three species remain unconfirmed. | MEX | *S. hernandezii*, *S. intermedia*, *S. maculosa*, *S. martiana*, *S. novogaliciana* |
| Saccata | Mainly distributed in Mexico; *S. saccata* extends to Costa Rica and possibly Panama; all three species morphologically similar; flowers white, with yellow column and lip base and numerous small red spots; column and lip long; lip differentiated into hypochile, mesochile, and epichile; mesochile horns long and curved; eye-spots absent; epichile trilobate and deeply folded; main fragrance components include monoterpenes (primarily eucalyptol and (*E*)-ocimene) and aromatic esters (e.g., methyl (*E*)-cinnamate); reported pollinators include *Euglossa viridissima* for *S. radiosa* and *Eufriesea caerulescens* for *S. saccata*; *Euglossa viridissima* has also been recorded visiting *S. saccata*. | CRI, ELS, GUA, HON, MEX, NIC | *S. pseudoradiosa*, *S. radiosa*, *S. saccata* |
| Stanhopeastrum (subg. *Stanhopeastrum*) | Distributed in lowland rainforests west of the Andes and across Mesoamerica; usually two relatively small flowers per inflorescence; flowers uniformly colored; simple lip lacking differentiation into hypochile, mesochile, epichile; mesochile horns absent; column short and straight; main fragrance components include monoterpenes (primarily eucalyptol), aromatic alcohols, and aromatic esters; bees may enter from the tip of the labellum, although lateral entry has been observed in *S. ecornuta*; pollinators include *Euglossa* species; *Eufriesea schmidtiana* and *Eulaema nigrita* have also been recorded at flowers of *S. ecornuta*. | BEL, COL, CRI, ECU, GUA, HON, NIC, PAN | *S. avicula*, *S. annulata*, *S. cirrhata*\*, *S. ecornuta*, *S. pulla* |
| Tigrina | Monospecific; endemic to the Sierra Madre Oriental of Mexico; flowers large, typically white, yellow, or cream, sometimes predominantly dark red to brown; column and lip long; lip differentiated into hypochile, mesochile, and epichile; mesochile horns long and curved; mesochile eye-spots often present; strong fragrance mainly composed of the aromatic ester phenylethyl acetate; reported pollinators of *S. tigrina* include *Euglossa viridissima* and, in northeastern Mexico, *Eufriesea caerulescens*. | MEX | *S. tigrina* |
| Wardii | Widespread across the distribution range of *Stanhopea*, from Mexico to Argentina; morphologically variable; flowers usually white, cream, or yellow, often with numerous small red spots; eye-spot often present; column and lip long; lip differentiated into hypochile, mesochile, and epichile; mesochile horns long and curved; fragrance components include monoterpenes (eucalyptol and myrcene) and aromatic compounds (e.g., benzyl benzoate, phenylethyl acetate, phenylethyl alcohol, and cinnamaldehyde); reported pollinators include *Eulaema polychroma* for *S. wardii* and *Eufriesea caerulescens* for a member of the *S. oculata* group; *Eufriesea rufocauda* has been collected carrying *S. wardii* pollinaria; *Euglossa hemichlora* is also recorded for *S. graveolens*, but its role in pollination is uncertain. | ARG**, BEL, BOL, COL, CRI, ECU, ELS, GUA, HON, MEX, NIC, PAN, PER, VEN | *S. confusa*, *S. costaricensis*, *S. dodsoniana*, *S. graveolens*, *S. greeri*, *S. guttulata* Lindl.\*, *S. nicaraguensis*, *S. oculata*, *S. ruckeri*, *S. wardii*, *S. whittenii*, *S. xytriophora* |
| Warszewicziana | Distributed in Mesoamerica; morphologically distinct; flowers usually uniformly white, cream, or yellow; eye-spots absent; column and lip long; lip differentiated into hypochile, mesochile, and epichile; hypochile flat and straight in *S. panamensis*, nearly hemispherical and deep in *S. warszewicziana*; main fragrance components of *S. panamensis* include aromatic esters (methyl salicylate and benzyl benzoate), whereas those of *S. warszewicziana* include monoterpenes (eucalyptol) and tetradecanal; *S. panamensis* pollinated by *Eufriesea ornata* and *S. warszewicziana* by *Eufriesea macroglossa*. | CRI, PAN | *S. panamensis*, *S. warszewicziana* |
| Unplaced Species | — | — | *S. esteponae* Archila & Chiron, *S. kroliana* Gioria & Campacci, *S. manriquei* Jenny & Nauray, *S. naurayi* Jenny |

(\*) marks tentative clade assignments of unsampled species.
(\*\*) mark questionable records from Argentina (Cúndom et al. 2009).

To better resolve *Stanhopea’s* position within the subtribe Stanhopeinae, we included several samples from the transcriptome dataset of Zhang et al. (2023). These were from 16 species of several genera in Stanhopeinae (*Acineta* Lindl., *Coryanthes* Hook., *Gongora* Ruiz & Pav., *Houlletia* Brongn., *Paphinia* Lindl., *Polycycnis* Rchb.f., and *Soterosanthus* F.Lehm. ex Jenny), Coeliopsidinae (*Lycomormium* Rchb.f. and *Peristeria* Hook.), Maxillariinae (*Maxillaria* Ruiz & Pav., *Bifrenaria* Lindl., *Ida* A.Ryan & Oakeley), Eriopsidinae (*Eriopsis* Lindl.), and Zygopetalinae (*Dichaea* Lindl. & *Zygopetalum* Hook.). Each genus was represented by a single species, except *Coryanthes,* which was represented by two (Table S2).

Additionally, we used sequences from the genomes of five species as outgroups: *Apostasia shenzhenica* Z.J.Liu & L.J.Chen, *Dendrobium catenatum* Lindl., *Ophrys sphegodes* Mill., *Phalaenopsis equestris* (Schauer) Rchb.f., and *Vanilla planifolia* Andrews. These species represented the tribes Apostasieae, Malaxideae, Orchideae, Vandeae, and Vanilleae, respectively (Table S3).

### DNA Extraction, Library Preparation, Target Enrichment, and Sequencing

First, we pulverized the dried leaf samples using a Retsch MM 200 vibrating mill (Retsch, Haan, Germany). Then, we extracted genomic DNA using the NucleoSpin Plant II Kit for DNA from Plants (Macherey-Nagel, Düren, Germany) according to the manufacturer’s protocol with an extended incubation time of up to two hours. Due to insufficient DNA yields from the herbarium material and from the silica-dried *Lueddemannia pescatorei* (117) and *Coeliopsis hyacinthosma* (118), we repeated DNA extractions for these specimens using a CTAB DNA extraction protocol (Neubig et al. 2014). Afterward, we measured the DNA concentration of each sample using a Qubit 4 Fluorometer with a 1x dsDNA High Sensitivity (HS) assay (Thermo Fisher Scientific, Waltham, Massachusetts, USA). We ran all samples on 0.8% agarose gels to assess DNA fragment size distribution as a quality control.

Subsequently, we sheared the DNA samples into 350 bp fragments using a Covaris M220 Focused-ultrasonicator (Covaris, Woburn, Massachusetts, USA). We visualized the resulting size distribution with High Sensitivity DNA ScreenTapes (HS D1000) on a TapeStation 4150 (Agilent Technologies, Santa Clara, California, USA). For library preparation, we used the NEBNext Ultra II DNA Library Prep Kit for Illumina (Version 6.1_5/20; New England Biolabs, Ipswich, Massachusetts, USA) with the Dual Index Primer Sets 1 and 2 NEBNext Multiplex Oligos for Illumina (New England Biolabs, Ipswich, Massachusetts, USA) according to the manufacturer’s protocol. We performed eight PCR cycles to enrich the adaptor-ligated DNA. Afterward, we measured the library concentration and fragment size distribution using the Qubit and TapeStation, respectively. Next, we pooled 19–20 samples per reaction, each containing 250 ng of each library (150 ng if DNA concentrations were lower) for subsequent target enrichment hybridization.

Then, we used the orchid-specific bait set, Orchidaceae963 (Eserman et al. 2021), for the target enrichment hybridization, following the “myBaits Hybridization Capture for Targeted NGS” user manual (Version 5.02, March 2022; Daicel Arbor Biosciences, Ann Arbor, MI, USA). We assembled the plant-specific blocker mix, incubated the hybridization reaction at 60°C overnight (at least 16 hours), and performed the cleanup at 60°C. The hybridized libraries were subsequently amplified for 12 PCR cycles. Then, we cleaned up the target enrichment PCR according to the user manual provided with the NucleoSpin Gel and PCR Clean-up Kit (Macherey-Nagel, Düren, Germany). After cleanup, we measured the DNA concentration using the Qubit and visualized the DNA fragment size distribution using the TapeStation. Finally, the enriched pools were sent to Novogene Germany (Novogene, Planegg, Germany) for sequencing on an Illumina NovaSeq X Plus platform (Illumina Inc., San Diego, CA, USA) using 150bp paired-end reads.

### Read Processing and Loci Assembly

First, we performed quality control of the raw paired-end reads using FastQC v.0.12.1 (Andrews 2010) and MultiQC v.1.29 (Ewels et al. 2016). We deduplicated raw reads using Clumpify.sh (BBTools v.39.28; Bushnell 2014). We used CAPTUS v.1.4.8 (Ortiz et al. 2026) to remove sequencing adaptors and low-quality sequences, conduct a *de novo* contig assembly, and extract nuclear loci. We trimmed leading and trailing read regions with average PHRED quality scores below 20 (--trimq 20) and discarded reads with average PHRED quality scores below 20 after trimming (--maq 20) using BBDuk (BBTools v39.28; Bushnell 2014). Then, we assembled our cleaned reads with a minimum contig depth of 5 (--min_count) and minimum length of 150 bp (--min_contig_len 150) using MEGAHIT v1.2.9 (Li et al. 2015). We extracted nuclear loci with a minimum of 65% identity (--nuc_min_identity 65) and 50% coverage (--nuc_min_coverage 50) relative to a refined reference set for 950 orchid loci from the Orchidaceae963 dataset (Lagou et al. 2024).

Then, we generated FASTA files for each locus, allowing up to three paralogs per sample and locus. We retained complete gene sequences, including exons and introns (-m NUC, -f GE, --max_paralogs 3). We extracted loci from the transcriptome data of 17 specimens (Table S2) and five outgroup genomes (Table S3) using CAPTUS with the same extraction parameters used for the target enrichment data. Then, we merged the target enrichment, transcriptome, and genome data, resulting in a dataset of 947 loci.

### Orthology Inference

We followed the workflow of Morales-Briones et al. (2022) with some modification. First, we used MAFFT v7.525 (Katoh and Standley 2013) with the automatic alignment option (--auto) to align nucleotide sequences and subsequently trimmed the alignment with trimAl v1.3 (Capella-Gutiérrez et al. 2009) using the automated trimming algorithm (-automated1). Then, we inferred initial maximum-likelihood (ML) trees for each homolog locus using IQ-TREE3 (Wong et al. 2026) with the extended model selection (-m MFP) option, without estimating node support. We then masked and pruned monophyletic clades and paraphyletic grades comprising sequences from the same specimen, retaining only the tip with the highest number of unambiguous characters in the trimmed alignment (Yang and Smith 2014). We used TreeShrink v.1.3.9 (Mai and Mirarab 2018) to remove long outlier tips with ‘maximum-mean’ mode and a 5% false positive error rate threshold (α), excluding outgroups from removal. We pruned paralog sequences using the tree-based “monophyletic outgroup” (MO) approach (Yang and Smith 2014). The MO approach roots each tree by the outgroups, traverses the rooted tree from root to tip, and retains the branch with more taxa when gene duplication is detected. When no taxon duplication was detected, we retained one-to-one orthologs, provided that the outgroup taxa were monophyletic and single-copy. For orthology inference, we treated specimens of Stanhopeinae, Coeliopsidinae, Maxillariinae, Eriopsidinae, and Zygopetalinae as ingroups, and *Apostasia shenzhenica*, *Dendrobium catenatum*, *Ophrys sphegodes*, *Phalaenopsis equestris*, and *Vanilla planifolia* as outgroups (Table S3). We retained ortholog loci with at least 23 taxa, recovering a total of 875 loci.

### Phylogenetic Analyses

We generated FASTA files for individual ortholog loci, aligned them with MAFFT, and cleaned the alignments with trimAl, as described above. We retained alignments at least 500 bp long and containing at least 45 taxa, yielding 755 ortholog loci. Then, we inferred ML gene trees with IQ-TREE3, using extended model selection and 1000 ultrafast bootstrap (UFBoot) replicates (-B 1000) for node support. We inferred a coalescent-based species tree with wASTRAL v1.22.3.7 (weighted ASTRAL; Zhang et al. 2025), which uses a threshold-free weighting scheme to reduce the impact of quartets with low support or long terminal branches. Branch lengths were estimated in coalescent units. We used *Apostasia shenzhenica* to root the tree and used local posterior probabilities (LPP; Zhang and Mirarab 2022) for node support. Additionally, we pruned tips of the putative natural hybrids *Stanhopea* × *fowlieana* (82), *S*. × *horichiana* Jenny (29), and *S*. × *lewisae* Ames & Correll (76) from the ortholog gene trees to assess potential conflict associated with their hybrid origin. This reduced dataset is hereafter referred to as ‘no_hyb’. We used wASTRAL to estimate a coalescence-based species tree for the ‘no_hyb’ dataset as described above.

Additionally, we generated homolog FASTA files containing the sequences retained in the 947 pruned and cleaned homolog trees. As with the ortholog files, we aligned the sequences with MAFFT, cleaned the alignments with trimAl, and inferred ML trees with IQ-TREE3, collapsing poorly supported branches (<20% UFBoot). Finally, we used ASTRAL-pro v1.22.3.6 (Zhang et al. 2025) to estimate a coalescent-based species tree with branch lengths in substitutions per site and LPP for node support, using *Apostasia shenzhenica* as the rooting taxon. We also pruned the three putative natural hybrids from the homolog trees and used ASTRAL-pro to estimate a coalescent-based species tree for the ‘no_hyb’ dataset as described above.

### Discordance and Hybridization Analyses

First, we explored gene tree discordance by calculating the number of concordant and discordant bipartitions on each node of the wASTRAL species tree using PhyParts (Smith et al. 2015). We used the 755 individual gene trees, considering only nodes with UFBoot support >70%. Then, we plotted pie charts in R (R Core Team 2024) for each node of the wASTRAL species tree, representing the proportions of concordant, discordant, uninformative, and missing bipartitions (https://bitbucket.org/dfmoralesb/conflict-analysis/). Additionally, to distinguish conflict from uncertainty associated with poorly supported branches, we conducted a Quartet Sampling (QS; Pease et al. 2018) analysis using a concatenated matrix of the 755 ortholog loci, partitioned by gene (--genetrees), the wASTRAL species tree, 1000 replicates, and RAxML-NG v.2.0.0 (Kozlov et al. 2019) as the ML engine. QS evaluates the relative support among the three possible quartet topologies for a node (Quartet Concordance, QC), the disparity between the sampled proportions of the two discordant quartet topologies (Quartet Differential, QD), and the proportion of informative quartet replicates (Quartet Informativeness, QI). We used RStudio to plot the QS scores and color-code the QC values at each node (https://bitbucket.org/dfmoralesb/conflict-analysis/). Next, we calculated indices for incomplete lineage sorting (ILS) and introgression/hybridization (IH) using Phytop v.0.3 (Shang et al. 2025) to assess their potential contribution to gene tree discordance. Phytop uses ASTRAL’s local quartet frequencies around each internal branch to assess patterns consistent with ILS and IH. We inferred species trees with wASTRAL as described above, using the option ‘-u 2’ to output local quartet frequencies as node labels. We used the resulting labeled tree as input to Phytop with default settings.

Lastly, we explored hybridization events using the quartet-based phylogenetic network method CAMUS v.1.0.0 (Constrained Algorithm Maximizing qUartetS; Willson and Warnow 2026). CAMUS constructs a rooted phylogenetic network from a constraint tree by adding reticulation edges to maximize the number of quartets the network satisfies, addressing scalability issues present in many traditional phylogenetic network methods. For network estimation, we used the wASTRAL tree as the constraint topology and the 755 ortholog trees. We removed all non-*Stanhopea* samples from both the constraint tree and gene trees, except *Phalaenopsis equestris* and *Dendrobium catenatum*, which were retained as outgroups. We collapsed nodes with UFBoot < 50 (-s 50) in the gene trees. To determine the number of reticulations, we analyzed the network series generated by CAMUS and chose the network at the point where the proportion of satisfied quartets plateaued, consistent with Willson and Warnow (2026).

All discordance and hybridization analyses were performed twice: once with the full data and once with the ‘no_hyb’ dataset.

Target enrichment sequencing raw reads generated for this study have been deposited in the NCBI Sequence Read Archive under BioProject PRJNA1545719 (see Table S1 for SRA accession numbers). Analysis files have been deposited in Dryad (Mollenhauer et al. 2026).

## Results

### Data Assembly and Orthology-Inference

Out of the 950 nuclear loci in our reference dataset (Lagou et al. 2024), we extracted 798 (*Stanhopea ecornuta* Lem., 22) to 837 (e.g., *S. whittenii* Soto Arenas, Salazar & G.Gerlach, 15) loci from the DNA libraries derived from silica-dried samples, and 651 (*S. ospinae* Dodson, 115) to 809 (*S. bueraremensis*, 116) loci from DNA libraries derived from herbarium material. On average, approximately 813 nuclear loci were extracted per specimen (Table S4). We found paralogs in all *Stanhopea* specimens, with counts ranging from 28 (*S*. *radiosa* Lem., 87) to 179 (*S*. × *fowlieana*, 82) for silica-dried specimens, and from 9 (*S*. *ospinae*, 115) to 44 (*S. bueraremensis*, 116) for the herbarium material. *Cirrhaea dependens* (103) had 332 paralogs, the highest count among all samples used in this study. The average across target enrichment samples was 70.63 paralogs per sample (Table S4). Our orthology inference yielded 755 loci, with a concatenated alignment length of 1,177,529 bp and a character occupancy of 79.88% across 98 specimens (Table S4). In total, 71 *Stanhopea* specimens representing 54 taxa (including three putative natural hybrids) from all current subgenera and sections (Gerlach 1999, 2023) were included in our phylogeny (Tables S1, S2).

### Nuclear Phylogenetic Reconstruction

We inferred the phylogenetic relationships within *Stanhopea* using an orthology-based phylogeny from nuclear target enrichment data. *Stanhopea* is monophyletic with maximum node support (LPP = 1; Fig. S1). Our subsequent analyses largely corroborate these results (Figs. S2, S3, S4).

**FIG. 3:**
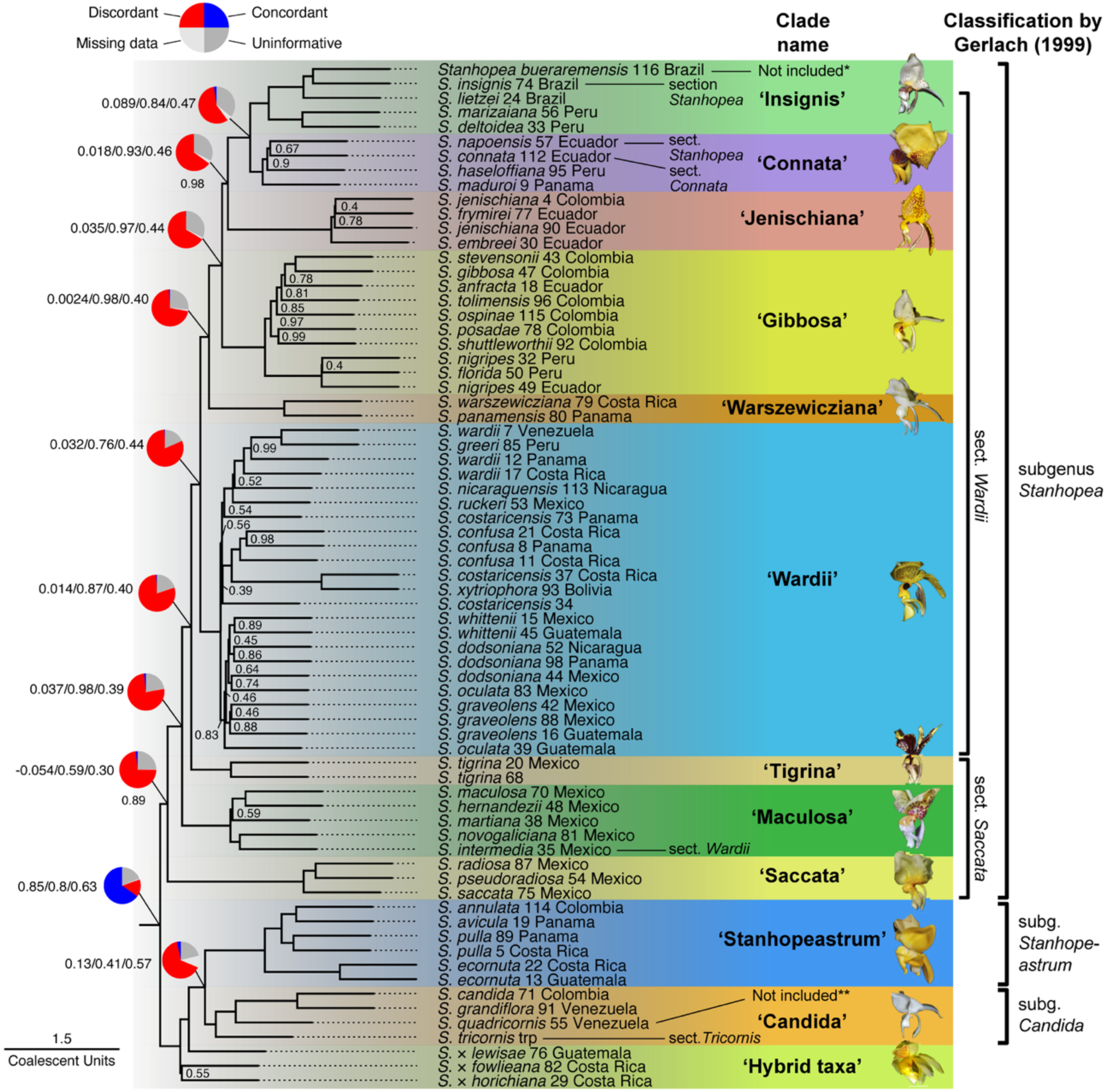
Coalescent-based species tree of the genus *Stanhopea* inferred from 755 nuclear orthologs using wASTRAL. Local Posterior Probabilities (LPP) are displayed at each node if <1. PhyParts pie charts and Quartet Sampling (QS) scores are shown for selected nodes. Pie charts show the proportions of concordant (blue), discordant (red), uninformative (dark gray), and missing (light gray) bipartitions. QS scores report Quartet Concordance (QC)/Quartet Differential (QD)/Quartet Informativeness (QI). Tip labels comprise the taxon name, sample identifier, and country of origin, where available (see Table S1 for further information). The label ‘trp’ denotes transcriptome data from Zhang et al. (2023). Brackets on the far right indicate subgenera and sections according to Gerlach (1999). Assignments that differ from the recovered clades are indicated beside the corresponding tip labels. Internal branch lengths are in coalescent units. Colored bands distinguish the eleven clades and the putative natural hybrid taxa. Clade names follow existing subgenera or sections or, where no corresponding taxonomic rank exists, the earliest-described species within the clade. Selected clades and the hybrid taxa are illustrated by representative flower images (for more detailed images of most flowers, see Fig. 2). Taxa illustrated, from bottom to top, are *S.* × *lewisae*, *S*. *candida*, *S*. *annulata*, *S*. *saccata*, *S*. *maculosa*, *S*. *tigrina*, *S*. *wardii*, *S*. *warszewicziana*, *S*. *gibbosa*, *S*. *jenischiana*, *S*. *connata*, and *S*. *insignis*. An asterisk (*) indicates a species not included in the 1999 treatment; two asterisks (**) indicate a taxon mentioned but excluded because of its potential hybrid status (Gerlach 1999). See Fig. S1 for a full tree depicting all sampled Stanhopeinae taxa and outgroups. Flower images are not to scale. Photo Credits: Günter Gerlach.

**FIG. 4:**
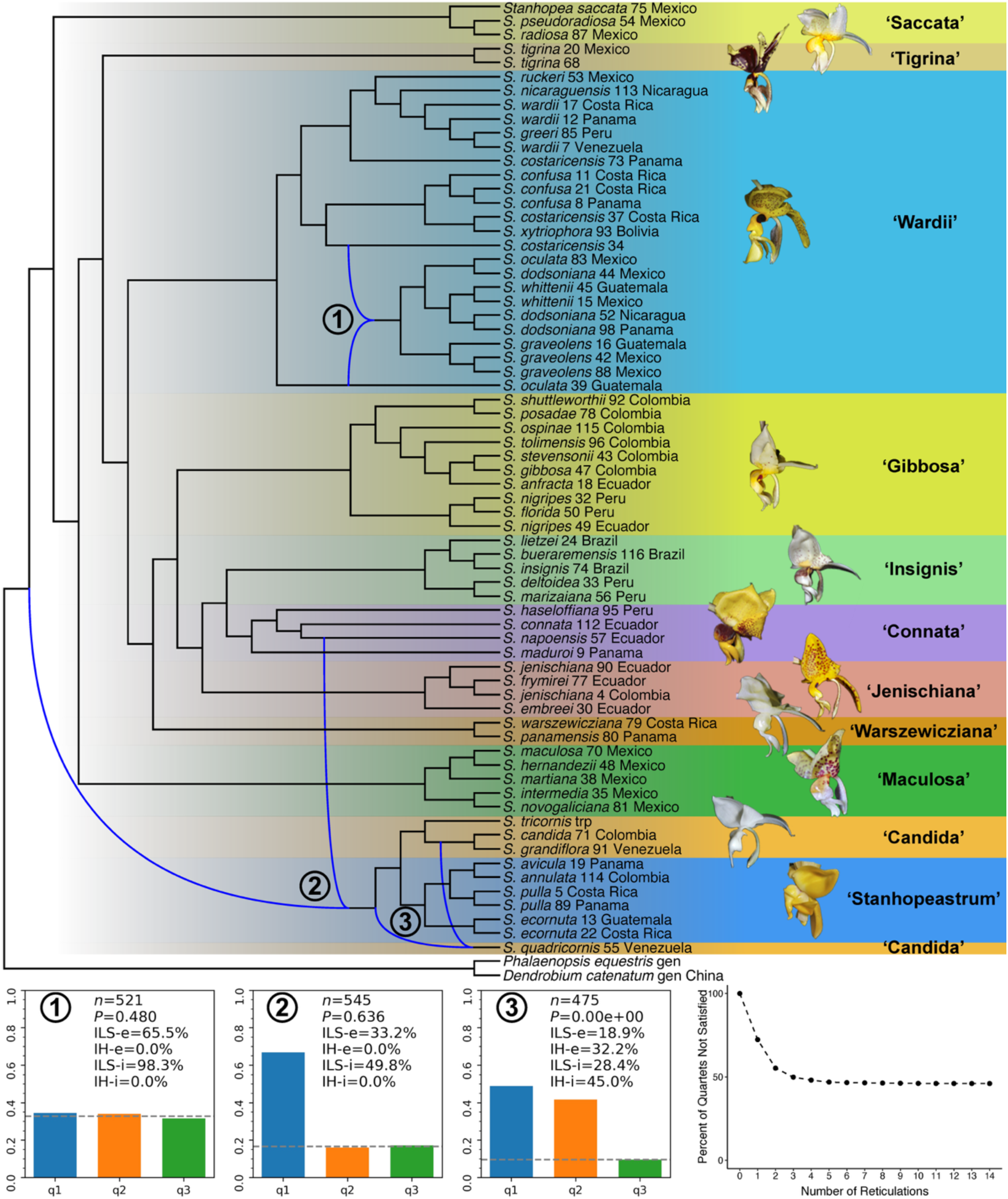
Selected phylogenetic network of *Stanhopea* inferred with CAMUS from 755 nuclear orthologs, excluding the putative natural hybrids *S.* × *fowlieana*, *S.* × *horichiana*, and *S.* × *lewisae* (‘no_hyb’ dataset). Blue curved branches indicate three candidate reticulations (1–3). The network was selected at the plateau in the proportion of unsatisfied quartets (lower right). Correspondingly numbered Phytop panels summarize quartet frequencies at selected branches of the wASTRAL species tree for comparison; they are not direct tests of the reticulations (see Fig. S8 for their positions). Bars show the relative frequencies of the three alternative topologies (q1–q3); *n*, number of gene trees; *P*, χ² test *P*-value for equality of q2 and q3; ILS-i and IH-i, incomplete lineage sorting and introgression/hybridization indices (higher values indicate stronger signals); ILS-e and IH-e, their estimated contributions to gene tree discordance. Tip labels, clade names, colors, and flower images as in Fig. 3; ‘gen’ denotes reference-genome data. See Fig. S11 for the network including all sampled taxa.

In the wASTRAL tree, the clade comprising *Sievekingia fimbriata*, *Coryanthes leucocorys* Rolfe, and *Coryanthes bergoldii* J.D.Kenn. ex Dodson was recovered as sister to *Stanhopea* (LPP = 0.92; Fig. S1). Quartet Sampling and PhyParts, however, indicated discordance at this node (Figs. S5, S6).

Most of the backbone nodes in *Stanhopea* had maximal support (Fig. 3), with a few exceptions, including the positions of the ‘Saccata’ and ‘Jenischiana’ clades (see below; Fig. 3). However, our discordance analyses revealed extensive underlying gene tree discordance (Fig. 3). Our Phytop analyses suggested that ILS and introgression/hybridization contributed to this conflict (Figs. S7, S8).

Within *Stanhopea,* we identified 11 clades and three putative hybrid taxa. The clades were named after existing subgenera or sections, or the first-described species of each clade (Fig. 3).

The first group includes the three putative natural hybrids and the ‘Candida’ and ‘Stanhopeastrum’ clades (Fig. 3). In the wASTRAL tree, *S.* × *lewisae* (*S*. *ecornuta* × *S*. *graveolens* Lindl.) is sister to the clade comprising ‘Candida’ and ‘Stanhopeastrum’. The other two putative hybrids, *S.* × *fowlieana* (*S*. *costaricensis* × *S*. *ecornuta*) and *S.* × *horichiana* (*S*. *ecornuta* × *S*. *wardii* Lodd. ex Lindl.), form a weakly supported clade (LPP = 0.55; Fig. 3). All three are believed to be naturally occurring hybrids (Gerlach 1999; Jenny 2010). Their placement shows strong phylogenetic instability across analyses. Although they are recovered near one of their parental species, *S*. *ecornuta* (Fig. 3), concordance analyses indicate extensive gene tree conflict and weak support for relationships among them (Figs. S2, S7, S9, S10). We recovered the sister relationship between the ‘Candida’ and ‘Stanhopeastrum’ clades with maximal support (Fig. 3), and this relationship was consistently recovered in further analyses (Figs. S2–S11). Despite this apparent topological stability, our concordance analyses consistently revealed substantial underlying gene tree discordance (Figs. S9, S10). The observed discordance is consistent with historical gene flow associated with the putative natural hybrids (Fig. S11). Following the removal of putative natural hybrids, the split into both clades received maximal support in both the ortholog and homolog phylogenetic reconstructions (Figs. S3, S4), and our concordance analyses showed strongly reduced alternative signals (Figs. S5, S6, S8).

The ‘Candida’ clade comprises *S. candida, S*. *grandiflora*, *S*. *quadricornis* Lindl., and *S*. *tricornis*. *Stanhopea tricornis*, previously under the monotypic sect. *Tricornis,* was placed as sister to the remaining taxa in the clade, while *S*. *quadricornis* was sister to the clade comprising *S*. *grandiflora* and *S*. *candida*. These relationships have maximum support in the ortholog phylogeny (Fig. 3), while support is slightly reduced in the homolog tree (Fig. S2). Despite this topological consistency, we observed substantial heterogeneity in gene tree signal across internal nodes, with increasing concordance towards shallower nodes (Figs. S9, S10). Phytop analyses were consistent with this trend, suggesting contribution from ILS and hybridization within the clade (Fig. S7). Following the removal of hybrid taxa, the clade’s topology remained largely unchanged (Figs. S3, S4). However, QS suggested an alternative placement of *S*. *quadricornis* (Fig. S5), and Phytop suggested historical hybridization/introgression associated with this taxon (Fig. S8). The hypothesis of historical gene flow within and between the ‘Stanhopeastrum’ and ‘Candida’ clades is further supported by our CAMUS analysis (Fig. 4).

The ‘Stanhopeastrum’ clade is sister to the ‘Candida’ clade and comprises *S. annulata* Mansf.*, S*. *avicula* Dressler, *S. ecornuta*, and *S*. *pulla* Rchb.f. The two *S*. *pulla* specimens from Panama and Costa Rica form a clade, as do the two *S*. *ecornuta* specimens from Guatemala and Costa Rica. *Stanhopea ecornuta* is sister to the other taxa in the clade. Moreover, *S*. *pulla* appears to be sister to *S*. *annulata* and *S*. *avicula*. All nodes within the ‘Stanhopeastrum’ clade have maximum support (Fig. 3). We also found signals of discordance across the clade (Figs. S9, S10). Phytop analyses generally suggested that ILS contributed to the observed discordance (Fig. S7). Removing putative hybrid taxa did not significantly alter the observed topology and concordance analyses (Figs. S3, S4, S5, S6, S8).

All the remaining taxa form a large clade (LPP = 0.89; Fig. 3) corresponding to subg. *Stanhopea* (Gerlach 1999). QS suggested an alternative topology at the node (Fig. 3). However, after pruning putative hybrid taxa, most of this conflict was resolved, suggesting an association with their placement (Fig. S5). Additionally, PhyParts revealed significant levels of discordance (Fig. S10), and Phytop suggested that ILS contributed to this conflict (Fig. S7).

Within this clade, the Mexican ‘Saccata’ clade appears to be sister to the remaining taxa and comprises *S. pseudoradiosa* Jenny & R.Gonzalez, *S. radiosa,* and *S. saccata* Bateman. *Stanhopea radiosa* and *S*. *pseudoradiosa* form a clade, with *S*. *saccata* as their sister taxon. This topology is fully supported in our ortholog phylogeny (Fig. 3). QS and PhyParts showed some gene tree concordance supporting the monophyly of the ‘Saccata’ clade (Figs. S9, S10). However, in the homolog phylogenetic reconstruction and QS, the divergence between *S*. *radiosa* and *S*. *pseudoradiosa* remained less well resolved (Figs. S2, S9), possibly reflecting a contribution from ILS, as suggested by Phytop (Fig. S7).

The ‘Maculosa’ clade is sister to the remaining taxa and includes S. *hernandezii* (Kunth) Schltr., *S*. *intermedia* Klinge, S. *maculosa* Knowles & Westc., *S*. *martiana* Bateman ex Lindl., and *S*. *novogaliciana* S.Rosillo. *Stanhopea intermedia* and *S*. *novogaliciana* form a clade that is sister to the remaining taxa within ‘Maculosa’. Furthermore, *S*. *martiana* appears to be sister to the clade comprising *S*. *maculosa* and *S*. *hernandezii*. The ‘Maculosa’ clade’s backbone node has maximum support (Fig. 3). We found extensive gene tree discordance across the clade (Figs. S9, S10), likely attributable to ILS, as suggested by Phytop (Fig. S7).

The small ‘Tigrina’ clade is fully supported and is sister to the remaining clades (Fig. 3). We observed some discordance, likely due to ILS (Figs. S7, S9, S10). It includes two specimens of *S. tigrina,* one from Mexico and the other with unknown origin (Fig. 3).

The ‘Saccata’, ‘Maculosa’, and ‘Tigrina’ clades were represented predominantly by specimens of Mexican origin (Fig. 3; Table S1). The species represented in these clades were previously included in sect. *Saccata* (Gerlach 1999), except *S. intermedia*, which was assigned to sect. *Wardii*.

The ‘Wardii’ clade is a large group that received maximum support (Fig. 3). However, QS and PhyParts revealed extensive gene tree discordance (Figs. S9, S10). Phytop suggested that high ILS levels could have contributed to the conflict at this node (Fig. S7). The topology within the ‘Wardii’ clade was poorly resolved, with QS and Phyparts indicating extensive gene tree discordance and suggesting an alternative topology (Figs. S9, S10). Phytop indicated high levels of ILS across the clade and a possible contribution from hybridization to the discordance (Fig. S7). Additionally, CAMUS inferred a candidate reticulation event involving a large clade within the group (Figs. 4, S11). The ‘Wardii’ clade includes multiple specimens of *S*. *wardii*, *S*. *costaricensis*, *S*. *confusa*, *S*. *whittenii*, *S*. *dodsoniana*, *S*. *oculata* (Lodd.) Lindl., and *S*. *graveolens* from various countries, as well as one specimen each of *S*. *greeri*, *S*. *nicaraguensis*, *S*. *ruckeri* Lindl., and *S*. *xytriophora* Rchb.f. Many of these taxa are paraphyletic or polyphyletic, further emphasizing the genetic conflict within the ‘Wardii’ clade (Fig. 3).

The ‘Warszewicziana’ clade comprises *S. panamensis* N.H.Williams & W.M.Whitten and *S*. *warszewicziana* Klotzsch and appears as sister to the remaining taxa. This clade has full support (Fig. 3), but we found extensive gene tree discordance (Figs. S9, S10). Phytop suggests that ILS contributed to this conflict (Fig. S7).

The ‘Gibbosa’ clade is fully supported (Fig. 3) but shows significant levels of gene tree discordance, likely associated with ILS, as suggested by Phytop (Figs. S7, S9, S10). It comprises nine taxa: *S. anfracta* Rolfe, *S. florida* Rchb.f., *S*. *gibbosa* Rchb.f., *S*. *nigripes* Rolfe, *S*. *ospinae*, *S*. *posadae* Jenny & Braem, *S*. *shuttleworthii* Rchb.f., *S*. *stevensonii* A.Mejia & R.Escobar ex Jenny, and *S*. *tolimensis*. The clade’s internal topology is generally poorly supported and shows significant gene tree discordance, possibly associated with ILS (Figs. S1, S2, S7, S9, S10).

The ‘Jenischiana’ clade was recovered as monophyletic (LPP = 1) and sister to the clade comprising ‘Connata’ and ‘Insignis’ (Fig. 3). The larger clade containing all three groups received LPP = 0.98, although QS and PhyParts indicated substantial gene tree discordance at this node (Figs. S9, S10). Phytop suggested that ILS might contribute to this conflict (Fig. S7). The clade’s internal topology is poorly resolved. It contains three species: *S. embreei* Dodson, *S*. *frymirei* Dodson, and *S*. *jenischiana* F.Kramer ex Rchb.f. (from Colombia and Ecuador), with the latter being polyphyletic (Fig. 3). The clade is also characterized by extensive gene tree discordance, likely associated with ILS (Figs. S7, S9, S10).

The remaining groups are the ‘Connata*’* and ‘Insignis*’* clades. The sister relationship between them received maximal support (Fig. 3) but exhibited strong gene tree discordance, likely associated with ILS, as suggested by Phytop (Figs. S7, S9, S10). The ‘Connata’ clade contains *S*. *connata* Klotzsch, *S*. *haseloffiana* Rchb.f., *S. maduroi* Dodson & Dressler, and *S*. *napoensis* Dodson. Its internal topology is poorly resolved (Fig. 3) and shows extensive gene tree conflict consistent with ILS, while CAMUS suggested possible gene flow involving other clades (Figs. 4, S7, S9, S10, S11). The ‘Insignis’ clade comprises *S*. *bueraremensis, S. deltoidea* Lem., *S*. *insignis*, *S*. *lietzei* (Regel) Schltr., and *S*. *marizaiana*. *Stanhopea deltoidea* and *S*. *marizaiana* are from Peru, while *S*. *lietzei*, *S*. *bueraremensis,* and *S*. *insignis* are from Brazil. The clade has maximum support (Fig. 3), but some conflict remains, likely associated with ILS (Figs. S7, S9, S10).

The selected CAMUS network for the ‘no_hyb’ dataset contained three candidate reticulations (Fig. 4). Phytop results differed among the three highlighted species tree branches for comparison. The branches represented in panels 1 and 2 showed no significant asymmetry between the two discordant quartet frequencies (P = 0.480 and P = 0.636, respectively), and both had IH-e and IH-i values of zero. In contrast, the branch represented in panel 3 showed significant asymmetry, with IH-e = 32.2% and IH-i = 45.0%, consistent with a contribution from introgression or hybridization.

## Discussion

Here we present the first comprehensive and robust phylogeny of the Neotropical orchid genus *Stanhopea*, based on 755 orthologous loci generated using a target enrichment approach. We found an overall well-supported subgeneric topology and recovered eleven clades within the genus (Figs. 3, 4). The ‘Candida’ and ‘Stanhopeastrum’ clades broadly correspond to the subgenera of the same names, while the remaining nine clades together represent subg. *Stanhopea*. Members of this last subgenus typically have a long, slender, arched column, a labellum divided into hypochile, mesochile, and epichile, and long, curved mesochile horns (Fig. 1; Gerlach 1999). Our results indicate that the five sections recognized within subg. *Stanhopea* by Gerlach (1999) require revision (Table 1). Table 2 summarizes the floral morphology, geographic distributions, and species assignments of the eleven clades, including tentative placements of unsampled species, and provides available information on floral fragrances and pollinators.

### ‘Candida’ clade

The ‘Candida’ clade comprises *Stanhopea candida*, *S. grandiflora*, *S. quadricornis*, and *S. tricornis* (Figs. 3, 4). Gerlach (1999) included *S. candida* and *S. grandiflora*, as well as *S. reichenbachiana* Roezl ex Rchb.f., which was not included in this study, within subg. *Candida*. However, he classified *S. tricornis* as the monospecific sect. *Tricornis* within subg. *Stanhopea* because its two forward-pointing petals form a tube with the labellum (Fig. 2). The close relationship between *S. tricornis* and subg. *Candida* found here is supported by previous phylogenetic studies (Gerlach 1999; Williams and Whitten 1999; Jenny 2010).

Moreover, *Stanhopea quadricornis* (also treated as *S*. × *quadricornis*) was believed to be a natural hybrid between *S*. *grandiflora* and *S*. *wardii* (Gerlach 1999; Jenny 2010). We found evidence that this taxon could indeed be of hybrid origin (Fig. 4), but further research is needed to verify its possible hybrid status. Its phylogenetic proximity to its putative parent, *S. grandiflora* (Gerlach 1999), is consistent with our inference of historical gene flow within a clade that includes *S*. *grandiflora* (Fig. 4). However, we could not detect gene flow among *S*. *quadricornis* and its other parental taxon, *S*. *wardii*.

Generally, members of the ‘Candida’ clade are relatively widespread in lowland rainforests across South America, particularly in the Amazon basin (Jenny 2010). They usually have short mesochile horns, but additionally, a second pair of thin horns associated with their hypochile (e.g., *Stanhopea grandiflora*; Fig. 1; Gerlach 1999; Jenny 2010). Previous works did not mention such hypochile horns for *S*. *tricornis*, but we found rudimentary hypochile horns on a Colombian specimen (Fig. S12). These horns therefore appear to be unique to the ‘Candida’ clade.

*Stanhopea reichenbachiana* could not be included due to insufficient material for DNA extraction. However, morphological evidence supports its close relationship with *S. grandiflora* (Gerlach 1999; Jenny 2010). Like other members of the ‘Candida’ clade, *S*. *reichenbachiana* lacks the large horns typically associated with the mesochile and shares other characteristic features of this subgenus, such as small hypochile horns (Table 2; Gerlach 1999; Jenny 2010). Thus, its classification in subg. *Candida* appears plausible.

### ‘Stanhopeastrum’ clade

The ‘Stanhopeastrum’ clade corresponds well to subg. *Stanhopeastrum*. In our analysis, we included four of the five species recognized by Gerlach (1999); only *S*. *cirrhata* Lindl. is missing. However, previous phylogenetic evidence supports the inclusion of *S*. *cirrhata* in subg. *Stanhopeastrum*, as it appears closely related to *S*. *annulata* (Gerlach 1999; Jenny 2010).

Members of the ‘Stanhopeastrum’ clade have a simple labellum that lacks the usual division into hypochile, mesochile, and epichile (Fig. 1; Gerlach 1999; Jenny 2010). Their pollination mechanism is also distinctive. In other *Stanhopea* species, bees enter the flower from the side and leave by falling through a tunnel formed by the column, epichile, and mesochile horns. In the ‘Stanhopeastrum’ clade, bees may enter from the tip of the labellum, crawl toward the floral osmophores, and back out along the same route (G. Gerlach pers. obs.). Lateral entry has also been observed in *S. ecornuta* (Dressler 1968). Whitten and Williams (1992) documented different *Euglossa* species as pollinators of the ‘Stanhopeastrum’ clade.

Our CAMUS analyses suggested historical reticulation involving lineages of the ‘Stanhopeastrum’ and ‘Candida’ clades and a possible connection involving *S. napoensis* in the ‘Connata’ clade (Figs. 4, S11). However, the Phytop results were not uniformly consistent with an introgression/hybridization signal at the species tree branches highlighted for comparison: panel 3 showed significant quartet-frequency asymmetry, whereas panels 1 and 2 did not (Fig. 4). These analyses summarize different aspects of gene tree discordance, and the absence of significant asymmetry does not exclude historical hybridization. We therefore interpret the inferred reticulations as hypotheses requiring further testing; their contribution to diversification remains unresolved.

### ‘Saccata’ clade

The ‘Saccata’ clade is sister to the remainder of subg. *Stanhopea*. All three species were previously placed in sect. *Saccata* (subg. *Stanhopea*), together with some additional species (Gerlach 1999). The species of this clade all occur in Mexico and share traits common to the subgenus (Table 2). An extreme morphological similarity among *S*. *pseudoradiosa*, *S*. *radiosa*, and *S*. *saccata* has been noted previously (Gerlach 1999).

### ‘Maculosa’ clade

The ‘Maculosa’ clade comprises *S. hernandezii*, *S*. *intermedia*, *S*. *maculosa*, *S*. *martiana*, and *S*. *novogaliciana* (Figs. 3, 4). Most taxa were previously included in sect. *Saccata* within subg. *Stanhopea*, except for *S*. *intermedia*, which was placed in sect. *Wardii* (Gerlach 1999). The taxa from the ‘Maculosa’ clade are mainly found in southern Mexico (Gerlach 1999; Jenny 2010). They tend to grow at altitudes above 1000 m (Jenny 2010). Their fragrance is usually relatively complex and comprises isoprenoids (including terpenoids), aromatic compounds (including phenylpropanoids), and/or nitrogenous compounds (Whitten and Williams 1992; G. Gerlach unpubl. data). The fragrance compositions of sympatric *S*. *intermedia* and *S*. *novogaliciana* appear quite similar, suggesting that they might attract the same pollinator, consistent with their phylogenetic relationship. By contrast, *S*. *hernandezii* and *S*. *martiana* each have distinct fragrance compositions (Table 2; Gerlach 2010).

### ‘Tigrina’ clade

The monospecific ‘Tigrina’ clade comprises *S. tigrina*, which was formerly included in sect. *Saccata* (within subg. *Stanhopea*; Figs. 3, 4). The species is endemic to Mexico, where it occurs in the Sierra Madre Oriental (Soto Arenas 2003). Overall, the species exhibits considerable variability in floral morphology and color. Its flowers have a strong, sweet fragrance (Gerlach 1999), and two bee species have been reported as pollinators (Table 2). Together, the ‘Saccata’, ‘Maculosa’, and ‘Tigrina’ clades comprise all species formerly included within sect. *Saccata*. The shared trilobate epichile and predominantly Mexican distribution help explain why these species were placed in the same section (Gerlach 1999; Jenny 2010). The epichile is usually deeply folded in the ‘Saccata’ clade, flat in ‘Maculosa’, and deeply trilobate in *S. tigrina* (Gerlach 1999). However, sect. *Saccata* is paraphyletic in our phylogeny and requires revision (Fig. 3; Table 2).

### ‘Wardii’ clade

The ‘Wardii’ clade is well-supported, but relationships within it remain largely unresolved (Figs. 3, 4). All species from the ‘Wardii’ clade were previously included in sect. *Wardii* of subg. *Stanhopea*, the most species-rich group (Gerlach 1999, 2023). Overall, the included taxa exhibit extreme morphological variability and are widespread throughout the genus’s distribution range (Gerlach 1999; Jenny 2010). Previous studies did not provide an identification key for sect. *Wardii* due to the enormous variability among its members, highlighting the difficulties in characterizing the section. The species generally have long, crescent-shaped mesochile horns, an elliptic epichile, and a long, curved column (Table 2; Gerlach 1999).

Diversification within this clade may be of relatively recent origin, potentially driven by shifts in pollinator availability. Hybridization may also have occurred among its members, as suggested by our CAMUS analyses (Fig. 4). These processes could explain much of the phylogenetic discordance, low node support, and polyphyly of many taxa. However, divergence-time estimates and additional hybridization tests are needed to gain further insights into the evolution of this clade.

Previous authors suggested that, while many species appear well-defined, the variability of a few taxa causes the taxonomic difficulty within the genus (Dodson and Frymire 1961). The ‘Wardii’ clade appears to account for many of these difficulties within *Stanhopea*. Nevertheless, some species appear monophyletic, such as *S*. *confusa* (Figs. 3, 4). Future research should address its diversity by accounting for morphological and ecological factors.

### ‘Warszewicziana’ clade

The ‘Warszewicziana’ clade comprises just two species, *S. panamensis* and *S. warszewicziana* (Figs. 3, 4), which were previously included in sect. *Wardii* of subg. *Stanhopea*. Both taxa are closely related despite morphological and ecological differences (Table 2). In particular, the hypochile is flat and straight in *S. panamensis* but deep and nearly hemispherical in *S. warszewicziana* (Gerlach 1999; Jenny 2010). We were unable to identify any characteristics unique to the clade and found no evidence of hybridization.

### ‘Gibbosa’ clade

All species from the ‘Gibbosa’ clade were previously included in sect. *Wardii* of subg. *Stanhopea* (Gerlach 1999, 2023). The clade is well supported, but some branches are very short, and some internal nodes are poorly resolved (Figs. 3, 4). Taxa from this clade are morphologically extremely variable and occur in tropical regions of northern South America and Mesoamerica. Pollinator records include *Euglossa* and *Eulaema* bees but are too sparse to assess pollinator specialization (Table 2; Jenny 2010). Further ecological data may help identify characteristics that distinguish this clade.

### ‘Jenischiana’ clade

All three taxa from the ‘Jenischiana’ clade were formerly included in sect. *Wardii* of subg. *Stanhopea* (Gerlach 1999). The clade is well-supported, but its internal branches are extremely short (Figs. 3, 4). Its members share the typical characteristics of sect. *Wardii* (Table 2; Gerlach 1999; Jenny 2010). Their fragrance is predominantly composed of different trans- and cis-methyl cinnamate isomers (90–99%) and attracts the same pollinator, *Eulaema bomboides* (Whitten and Williams 1992; G. Gerlach unpubl. data). All three taxa are morphologically and ecologically extremely similar, with some difference in their altitudinal distribution. While *S*. *frymirei* is primarily a lowland taxon, *S*. *embreei* and *S*. *jenischiana* occur at higher altitudes (Jenny 2010). The morphological similarity among these three taxa has been noted previously (Gerlach 1999).

### ‘Connata’ clade

Taxa of the ‘Connata’ clade were previously classified into three distinct sections, and their close relationship was not previously recognized. *Stanhopea haseloffiana* and *S. maduroi* were grouped within sect. *Wardii*, whereas *S. napoensis* was classified in sect. *Stanhopea* and *S. connata* in the monotypic sect. *Connata*, all within subg. *Stanhopea* (Fig. 3; Gerlach 1999). In *S. connata*, the base of the hypochile is fused to the column, the character that distinguished sect. *Connata* (Gerlach 1999). Likewise, *S. napoensis* is distinct due to its hemispherical hypochile and was therefore classified within sect. *Stanhopea*, which comprised only two species (Gerlach 1999). Our network analysis suggests possible historical gene flow involving the lineage of *S. napoensis* (Fig. 4), but whether this contributed to its distinctive hypochile remains unknown. The placement of species from sections *Connata*, *Stanhopea*, and *Wardii* (Gerlach 1999) within this clade highlights the discrepancy between these sections and the recovered phylogenetic relationships. Their morphological differences illustrate the possible variability among closely related taxa within *Stanhopea*.

### ‘Insignis’ clade

The ‘Insignis’ clade comprises *S. bueraremensis*, *S. deltoidea*, *S. insignis*, *S. lietzei*, and *S. marizaiana* (Figs. 3, 4). While *S. deltoidea*, *S. lietzei*, and *S. marizaiana* (often alternatively spelled “*S. marizana*”) were previously included in sect. *Wardii*, *S. insignis* was placed in sect. *Stanhopea*, both within subg. *Stanhopea*. *Stanhopea bueraremensis* was not yet included in the treatment but is morphologically similar to members of sect. *Wardii* (Gerlach 1999, 2023; Campacci and Marçal 2010; Jenny 2010). All taxa have the typical subg. *Stanhopea* characteristics (Table 2). Different *Eufriesea* species have been recorded as pollinators of *S. insignis*, *S. lietzei*, and *S. marizaiana* (Whitten and Williams 1992; Pansarin and Amaral 2009; G. Gerlach, pers. obs.). The placement of *S. insignis* in this clade and *S. napoensis* in ‘Connata’ separates the only two species assigned to sect. *Stanhopea* by Gerlach (1999) (Fig. 3).

### Applicability of Gerlach’s (1999) Treatment

The three subgenera *Candida*, *Stanhopeastrum*, and *Stanhopea* recognized by Gerlach (1999) could be retained with revised circumscriptions, based on morphological (Fig. 1) and phylogenetic evidence (Fig. 3). However, the sectional classification within subg. *Stanhopea* requires revision. Our results showed that sect. *Saccata* is paraphyletic, sect. *Stanhopea* is polyphyletic, the monotypic sect. *Connata* is nested within a larger clade containing species from other sections, and sect. *Tricornis* falls outside of subg. *Stanhopea* (Fig. 3). Most species of subg. *Stanhopea* were assigned to sect. *Wardii* (Gerlach 1999), but our analyses resolve them in several distinct clades (Fig. 3). Thus, sect. *Wardii*, as previously circumscribed, does not correspond to the monophyletic ‘Wardii’ clade recovered here. The species assignments summarized in Table 2 provide a preliminary framework for revising the infrageneric classification of *Stanhopea*.

Although revisions at the subgeneric and sectional levels appear relatively straightforward, species determination within these clades remains highly challenging. Our analyses show multiple poorly resolved nodes across the genus, particularly within the ‘Wardii’ clade (Figs. 3, 4). We sometimes had difficulty identifying characteristics that could define our clades due to a lack of data, variability within species, or morphological similarity among species across clades (Figs. 2, 3; Table 2), as noted by previous authors (Dodson and Frymire 1961; Gerlach 1999; Jenny 2010). Moreover, some species were described based on minute morphological differences or even on floral color and the presence or absence of eye-spots (e.g., Gerlach 1999). Yet, traits such as coloration can be highly variable and change rapidly in response to the environment (Sapir et al. 2021), making them potentially unreliable as sole criteria for species identification and characterization. Such practices are problematic, especially within a taxonomically complex genus like *Stanhopea*, and highlight the need for greater consistency in species delimitation. Our results raise questions about the taxonomic status of several currently accepted *Stanhopea* species and highlight the need for further investigation of species boundaries. Additionally, as diversification in *Stanhopea* is likely pollinator-driven (Dodson and Frymire 1961), ecological data will be essential for reliable species delimitation.

Other orchid genera face similar problems, and studies of them illustrate how additional evidence can help evaluate the floral differences used to separate species. In *Ophrys*, different species criteria have led to the recognition of dozens to hundreds of species (Joffard et al. 2022). Within sect. *Pseudophrys*, an integrative analysis of genetic data, floral measurements, and floral fragrance supported treating *O. funerea* and *O. zonata* as a single species despite slight morphological differences (Joffard et al. 2022). In *Gongora*, another genus of subtribe Stanhopeinae, species diagnoses rely largely on floral morphology, and taxonomic confusion has accumulated. For example, morphologically similar plants co-occurring in Costa Rica had three distinct fragrance profiles, each associated with a largely different set of euglossine bees (Hetherington-Rauth and Ramírez 2016). In the ‘Jenischiana’ clade, the three taxa share similar floral traits and the same pollinator, and our phylogeny recovered *S. jenischiana* as polyphyletic (Fig. 3; Table 2). Together, these observations warrant a population-level test of species boundaries in this clade.

### Other Taxonomic Treatments

The first taxonomic treatment (Lindley 1852) recognized four sections, of which sect. *Ecornuta* can be associated with our combined ‘Candida’ and ‘Stanhopeastrum’ clades. The remaining sections are either para- or polyphyletic and do not correspond to any of our clades (Fig. 3). Thus, this treatment has limited applicability, likely due to insufficient data, as previously suggested (Lindley 1852; Jenny 2010).

The second treatment (Reichenbach 1858) proposed a subdivision into three subgenera. This system broadly corresponds to the subgeneric treatment introduced by Gerlach (1999) and to the major clades recovered here. However, some taxon assignments are inconsistent with our phylogeny, particularly those within subgenera *Eburneae* and *Genuinae* (Reichenbach 1858). In contrast, subg. *Stanhopeastrum* remains in use despite repeated changes in rank (Pfitzer 1889; Gerlach 1999, 2023; Szlachetko 2007).

Pfitzer (1889) recognized *Stanhopeastrum* at generic rank, a decision we consider unnecessary given the phylogenetic relationships recovered here (Fig. 3). He introduced six sections, four of which were monotypic. The remaining two sections are polyphyletic (Fig. 3), highlighting the artificiality of this treatment (Pfitzer 1889).

Szlachetko (2007) divided the genus into four genera: *Stanhopeastrum*, *Gerlachia* (comprising only *G*. *tricornis*), *Tadeastrum,* and *Stanhopea*. We consider these rank changes unnecessary, as they largely reflect the same phylogenetic structure at a different taxonomic level. In particular, *S*. *tricornis* is nested within our ‘Candida’ clade (Fig. 3), supporting its retention alongside the other members of this clade. Furthermore, Szlachetko (2007) did not provide a clear circumscription of his redefined genus *Stanhopea,* leaving its diagnostic characters unclear.

We consider the treatments of Reichenbach (1858) and Gerlach (1999) to be most complete and reliable for *Stanhopea*, whereas the other treatments do not reflect the recovered phylogenetic relationships.

### Hybrid Taxa

The three putative hybrids occur near the ‘Candida’ and ‘Stanhopeastrum’ clades (Fig. 3). Their shared putative parent, *S*. *ecornuta*, is nested within the ‘Stanhopeastrum’ clade (Fig. 3). This could explain their variable phylogenetic position close to that clade. The remaining parental taxa are all nested within the ‘Wardii’ clade. Although we could not confirm their hybrid status, their inclusion influenced the inferred hybridization patterns within *Stanhopea* (Figs. 3, 4, S3, S11). All putative parental taxa co-occur in the regions where these presumed hybrids occur (Jenny 2010), making a natural hybrid origin involving these parental species plausible. However, these hypotheses should be treated with caution, and further research, including chloroplast data, is needed to confirm their origin and identify their parental taxa.

## Conclusion

The eleven clades identified here broadly correspond to Gerlach’s (1999) morphologically defined subgenera, but our phylogenetic evidence provides little support for his sectional classification. Morphological convergence may explain similar floral morphologies in distantly related *Stanhopea* lineages, while rapid or recent radiations may have contributed to poor resolution among closely related species. Our phylogenetic reconstruction provides a basis for future taxonomic revisions. The main challenge is consistently delimiting species within *Stanhopea*, as substantial variation is accepted within some species, while minute morphological differences are used to distinguish others. This inconsistency may have contributed to an overestimation of species diversity in the genus. Most of the genus is relatively well-resolved, but relationships within the ‘Wardii’ clade remain particularly difficult to resolve. Several of its species are not monophyletic (Fig. 3), and the floral characters used to separate them are variable. Even the pair of teeth at the base of the hypochile described for *S. wardii* is absent in many specimens of that species and occasionally occurs in *S. oculata*, leading Dodson and Frymire (1961) to reject it as a diagnostic character. As part of an integrative approach to species delimitation, future studies should sample multiple individuals within and among populations of the ‘Wardii’ and ‘Jenischiana’ clades to test whether the labellum characters used to distinguish species consistently correspond to differences in fragrance, pollinator use, and genetic variation. Clearer species boundaries could also inform conservation efforts as deforestation continues to threaten Neotropical rainforests and their inhabitants.

## Acknowledgments

We thank Martina Silber and Silvia Wienken for assistance with laboratory work, and Bert Klein and Brigitte Ertl for maintaining the living *Stanhopea* collection at BGM. We thank Jutta Babczinsky and Katharina Bohley for their assistance in gathering documentation on the collection data. We also thank Hong Ma and Guojin Zhang for sharing their transcriptome data for multiple taxa. We are grateful to the Carl Friedrich von Siemens Foundation for funding part of the molecular work of this project. Finally, we thank the two anonymous reviewers and the Associate Editor for their helpful comments on an earlier version of this manuscript.

## Author Contributions

Conceptualization: GG, GK, DFMB; Formal analysis: MM, DFMB; Funding acquisition: GK; Investigation: MM; Resources: GK; Supervision: GK, DFMB; Visualization: MM, DFMB; Writing – original draft: MM; Writing – review and editing: all authors.

---

**TABLE S1:** Additional information on the individual *Stanhopea* and outgroup specimens sampled and sequenced for our phylogenetic reconstruction. Accession numbers identify individuals in the living collection of the Botanical Garden Munich-Nymphenburg (BGM). Voucher material refers to herbarium specimens, prepared from corresponding living-collection individuals. Herbarium acronyms: M, Bavarian State Collection for Botany (BSM-SNSB); MO, Missouri Botanical Garden. Herbarium barcodes are provided where available. An em dash indicates that information is not provided for that field.

| **Species Name** | **Sample Identifier** | **Country** | **Accession Number** | **Tissue Source** | **Identified by** | **SRA accession number** | **Voucher Material** |
|---|---|---|---|---|---|---|---|
| *Anguloa brevilabris* | 69 | Colombia | 1994/3280-1 | Fresh Material | G. Gerlach | SRR41295983 | J. Babczinsky and G. Gerlach, 94/3280 (M; alcohol collection) |
| *Cirrhaea dependens* | 103 | Brazil | 1992/0185-1 | Fresh Material | G. Gerlach | SRR41295982 | J. Babczinsky and G. Gerlach, 92/185 (M; alcohol collection) |
| *Coeliopsis hyacinthosma* | 118 | Panama | 2000/2925-2 | Fresh Material | G. Gerlach | SRR41295971 | A. Maduro 27, 2000/2925 (M; alcohol collection) |
| *Embreea herrenhusana* | 102 | Ecuador | 2014/1834-1 | Fresh Material | G. Gerlach | SRR41295948 | — |
| *Lueddemannia pescatorei* | 117 | Colombia | 1992/3661-1 | Fresh Material | G. Gerlach | SRR41295937 | BGM, 3661/92 (M; alcohol collection) |
| *Sievekingia fimbriata* | 105 | Panama | 2002/1961-2 | Fresh Material | G. Gerlach | SRR41295962 | — |
| *Stanhopea anfracta* | 18 | Ecuador | 1995/3612-1 | Fresh Material | G. Gerlach | SRR41295991 | J. Babczinsky and G. Gerlach, GG-1213 (M) |
| *S. annulata* | 114 | Colombia | N/A | Herbarium | G. Gerlach | SRR41295928 | J. Babczinsky and G. Gerlach, GG-1054 (M; M-0342942) |
| *S. avicula* | 19 | Panama | 2008/1815-1 | Fresh Material | G. Gerlach | SRR41295957 | Kenneth R. Reading, s.n. (MO; MO-020540) |
| *S. bueraremensis* | 116 | Brazil | N/A | Herbarium | G. Gerlach | SRR41295956 | J. Babczinsky and G. Gerlach, GG-0951 (M; M-0342943) |
| *S. candida* | 71 | Colombia | 1992/3666-2 | Fresh Material | G. Gerlach | SRR41295981 | J. Babczinsky and G. Gerlach, GG-1230 (M) |
| *S. confusa* | 8 | Panama | 2004/2525-1 | Fresh Material | G. Gerlach | SRR41295978 | J. Babczinsky and G. Gerlach, GG-1199 (M) |
| *S. confusa* | 11 | Costa Rica | 2003/2634-1 | Fresh Material | G. Gerlach | SRR41295980 | — |
| *S. confusa* | 21 | Costa Rica | 1992/3249-1 | Fresh Material | G. Gerlach | SRR41295979 | J. Babczinsky and G. Gerlach, GG-1131 (M) |
| *S. connata* | 112 | Ecuador | N/A | Herbarium | G. Gerlach | SRR41295977 | J. Babczinsky and G. Gerlach, GG-1104 (M; M-0342939) |
| *S. costaricensis* | 34 | Venezuela (likely incorrect) | 1999/2390-1 | Fresh Material | G. Gerlach | SRR41295976 | G. Gerlach, 99/2390 (M; alcohol collection) |
| *S. costaricensis* | 37 | Costa Rica | 2003/2635-1 | Fresh Material | G. Gerlach | SRR41295975 | — |
| *S. costaricensis* | 73 | Panama | 2002/3068-1 | Fresh Material | G. Gerlach | SRR41295974 | J. Babczinsky and G. Gerlach, GG-770 (M) |
| *S. deltoidea* | 33 | Peru | 2009/2337 | Fresh Material | G. Gerlach | SRR41295973 | Dick Hartley, 2009/2337 (M; alcohol collection) |
| *S. dodsoniana* | 44 | Mexico | 2002/2291-1 | Fresh Material | G. Gerlach | SRR41295972 | J. Babczinsky and G. Gerlach, GG-1033 (M) |
| *S. dodsoniana* | 52 | Nicaragua | 2001/0409-1 | Fresh Material | G. Gerlach | SRR41295970 | J. Babczinsky and G. Gerlach, GG-1171 (M) |
| *S. dodsoniana* | 98 | Panama | —/1298-1 | Fresh Material | G. Gerlach | SRR41295969 | — |
| *S. ecornuta* | 13 | Guatemala | 1999/2967-1 | Fresh Material | G. Gerlach | SRR41295955 | J. Babczinsky and G. Gerlach, GG-1056 (M) |
| *S. ecornuta* | 22 | Costa Rica | 1992/3259-1 | Fresh Material | — | SRR41295968 | J. Babczinsky and G. Gerlach, GG-1037 (M) |
| *S. embreei* | 30 | Ecuador | 2003/1715-1 | Fresh Material | G. Gerlach | SRR41295954 | — |
| *S. florida* | 50 | Peru | 2009/1172-1 | Fresh Material | G. Gerlach | SRR41295953 | — |
| *S. frymirei* | 77 | Ecuador | 2007/0066-1 | Fresh Material | G. Gerlach | SRR41295952 | G. Gerlach, 07/0066 (M; alcohol collection) |
| *S. gibbosa* | 47 | Colombia | 1992/3667-1 | Fresh Material | G. Gerlach | SRR41295951 | J. Babczinsky and G. Gerlach, GG-1039 (M) |
| *S. grandiflora* | 91 | Venezuela | 2013/1950 | Fresh Material | G. Gerlach | SRR41295950 | — |
| *S. graveolens* | 16 | Guatemala | 1999/3287-1 | Fresh Material | G. Gerlach | SRR41295949 | J. Babczinsky and G. Gerlach, GG-1265 (M) |
| *S. graveolens* | 42 | Mexico | 2002/2293-1 | Fresh Material | G. Gerlach | SRR41295999 | J. Babczinsky and G. Gerlach, GG-1118 (M) |
| *S. graveolens* | 88 | Mexico | 2002/2290-1 | Fresh Material | G. Gerlach | SRR41295998 | J. Babczinsky and G. Gerlach, GG-1087 (M) |
| *S. greeri* | 85 | Peru | 2003/2460-1 | Fresh Material | G. Gerlach | SRR41295997 | J. Babczinsky and G. Gerlach, GG-1089 (M) |
| *S. haseloffiana* | 95 | Peru | 2009/0205-1 | Fresh Material | G. Gerlach | SRR41295996 | — |
| *S. hernandezii* | 48 | Mexico | 1992/3098-1 | Fresh Material | G. Gerlach | SRR41295995 | J. Babczinsky and G. Gerlach, GG-1094 (M) |
| *S. insignis* | 74 | Brazil | —/0520-1 | Fresh Material | G. Gerlach | SRR41295994 | J. Babczinsky and G. Gerlach, GG-1091 (M) |
| *S. intermedia* | 35 | Mexico | 2010/2538-1 | Fresh Material | G. Gerlach | SRR41295993 | J. Babczinsky and G. Gerlach, GG-1264 (M) |
| *S. jenischiana* | 4 | Colombia | 1992/3845-1 | Fresh Material | — | SRR41295992 | — |
| *S. jenischiana* | 90 | Ecuador | 2002/1122-1 | Fresh Material | G. Gerlach | SRR41295939 | J. Babczinsky and G. Gerlach, GG-2449 (M) |
| *S. lietzei* | 24 | Brazil | 2009/1047-1 | Fresh Material | G. Gerlach | SRR41295938 | — |
| *S. maculosa* | 70 | Mexico | 2012/2430-1 | Fresh Material | G. Gerlach | SRR41295936 | J. Babczinsky and G. Gerlach, GG-1286 (M) |
| *S. maduroi* | 9 | Panama | 2004/2523-1 | Fresh Material | G. Gerlach | SRR41295935 | G. Gerlach, 04/2523 (M; alcohol collection) |
| *S. marizaiana* | 56 | Peru | 2012/0877-1 | Fresh Material | — | SRR41295934 | — |
| *S. martiana* | 38 | Mexico | 1999/3314-1 | Fresh Material | G. Gerlach | SRR41295933 | J. Babczinsky and G. Gerlach, GG-810 (M) |
| *S. napoensis* | 57 | Ecuador | N/A | Herbarium | G. Gerlach | SRR41295932 | J. Babczinsky and G. Gerlach, GG-1060 (M; M-0342937) |
| *S. nicaraguensis* | 113 | Nicaragua | N/A | Herbarium | G. Gerlach | SRR41295967 | J. Babczinsky and G. Gerlach, GG-1058 (M; M-0342936) |
| *S. nigripes* | 32 | Peru | 1994/3359-1 | Fresh Material | G. Gerlach | SRR41295966 | G. Gerlach, 94/3359 (M; alcohol collection) |
| *S. nigripes* | 49 | Ecuador | 2003/1714-1 | Fresh Material | — | SRR41295965 | J. Babczinsky and G. Gerlach, GG-1259 (M) |
| *S. novogaliciana* | 81 | Mexico | 2000/3843-1 | Fresh Material | G. Gerlach | SRR41295964 | J. Babczinsky and G. Gerlach, GG-1032 (M) |
| *S. oculata* | 39 | Guatemala | 1973/0577-1 | Fresh Material | G. Gerlach | SRR41295963 | J. Babczinsky and G. Gerlach, GG-1036 (M) |
| *S. oculata* | 83 | Mexico | 1999/3321-1 | Fresh Material | — | SRR41295961 | — |
| *S. ospinae* | 115 | Colombia | N/A | Herbarium | G. Gerlach | SRR41295960 | J. Babczinsky and G. Gerlach, GG-1267 (M; M-0342935) |
| *S. panamensis* | 80 | Panama | 2004/2514-1 | Fresh Material | G. Gerlach | SRR41295947 | J. Babczinsky and G. Gerlach, GG-1180 (M) |
| *S. posadae* | 78 | Colombia | 2012/0875-1 | Fresh Material | — | SRR41295946 | — |
| *S. pseudoradiosa* | 54 | Mexico | 2006/2262-1 | Fresh Material | G. Gerlach | SRR41295945 | — |
| *S. pulla* | 5 | Costa Rica | 2015/1837-1 | Fresh Material | G. Gerlach | SRR41295944 | J. Babczinsky and G. Gerlach, GG-1249 (M) |
| *S. pulla* | 89 | Panama | 2002/3072-1 | Fresh Material | G. Gerlach | SRR41295943 | J. Babczinsky and G. Gerlach, GG-1250 (M) |
| *S. quadricornis* | 55 | Venezuela | 2013/1953-1 | Fresh Material | G. Gerlach | SRR41295942 | — |
| *S. radiosa* | 87 | Mexico | 1999/3319-1 | Fresh Material | — | SRR41295941 | J. Babczinsky and G. Gerlach, GG-1055 (M) |
| *S. ruckeri* | 53 | Mexico | 2001/2488-1 | Fresh Material | G. Gerlach | SRR41295940 | J. Babczinsky and G. Gerlach, GG-1764 (M) |
| *S. saccata* | 75 | Mexico | 1999/3304-1 | Fresh Material | G. Gerlach | SRR41295990 | J. Babczinsky and G. Gerlach, GG-1116 (M) |
| *S. shuttleworthii* | 92 | Colombia | 2006/2260-1 | Fresh Material | G. Gerlach | SRR41295989 | — |
| *S. stevensonii* | 43 | Colombia | 1998/3273-1 | Fresh Material | G. Gerlach | SRR41295988 | J. Babczinsky and G. Gerlach, GG-1256 (M) |
| *S. tigrina* | 20 | Mexico | 1999/3301-1 | Fresh Material | G. Gerlach | SRR41295987 | — |
| *S. tigrina* | 68 | Brazil (likely incorrect) | 2001/2009-1 | Fresh Material | G. Gerlach | SRR41295986 | — |
| *S. tolimensis* | 96 | Colombia | 1996/4387-1 | Fresh Material | G. Gerlach | SRR41295985 | J. Babczinsky and G. Gerlach, GG-1205 (M) |
| *S. wardii* | 7 | Venezuela | X/0429-1 | Fresh Material | G. Gerlach | SRR41295930 | — |
| *S. wardii* | 12 | Panama | 2004/2518-1 | Fresh Material | G. Gerlach | SRR41295984 | J. Babczinsky and G. Gerlach, GG-2628 (M) |
| *S. wardii* | 17 | Costa Rica | 2003/2633-1 | Fresh Material | G. Gerlach | SRR41295931 | — |
| *S. warszewicziana* | 79 | Costa Rica | 2012/2428-1 | Fresh Material | G. Gerlach | SRR41295929 | J. Babczinsky and G. Gerlach, 2012/2428 (M; alcohol collection) |
| *S. whittenii* | 15 | Mexico | 2009/2481-1 | Fresh Material | G. Gerlach | SRR41295927 | — |
| *S. whittenii* | 45 | Guatemala | 1999/2988-1 | Fresh Material | G. Gerlach | SRR41295926 | J. Babczinsky and G. Gerlach, GG-1052 (M) |
| *S. × fowlieana* | 82 | Costa Rica | 2008/0912-1 | Fresh Material | G. Gerlach | SRR41295925 | J. Babczinsky and G. Gerlach, GG-1236 (M) |
| *S. × horichiana* | 29 | Costa Rica | 2008/0919-1 | Fresh Material | G. Gerlach | SRR41295924 | G. Gerlach, 08/0919 (M; alcohol collection) |
| *S. × lewisae* | 76 | Guatemala | 2006/2274 | Fresh Material | G. Gerlach | SRR41295959 | J. Babczinsky and G. Gerlach, GG-1246 (M) |
| *S. xytriophora* | 93 | Bolivia | 1992/3083-1 | Fresh Material | G. Gerlach | SRR41295958 | J. Babczinsky and G. Gerlach, GG-1143 (M) |

**TABLE S2:** List of transcriptome samples from Zhang et al. (2023). The transcriptome assemblies were provided directly by the authors.

| **Species Name** | **Sample name** | **Subfamily** | **Tribe** | **Subtribe** | **Country** | **Source** |
|---|---|---|---|---|---|---|
| *Acineta hrubyana* Rchb.f. | Acineta_hrubyana_trp | Epidendroideae | Cymbidieae | Stanhopeinae | Colombia | Zhang et al. (2023) |
| *Bifrenaria harrisoniae* (Hook.) Rchb.f. | Bifrenaria_harrisoniae_trp | Epidendroideae | Cymbidieae | Maxillariinae | Brazil | Zhang et al. (2023) |
| *Coryanthes bergoldii* J.D.Kenn. ex Dodson | Coryanthes_bergoldii_trp | Epidendroideae | Cymbidieae | Stanhopeinae | Ecuador | Zhang et al. (2023) |
| *Coryanthes leucocorys* Rolfe | Coryanthes_leucocorys_trp | Epidendroideae | Cymbidieae | Stanhopeinae | — | Zhang et al. (2023) |
| *Dichaea morrisii* Fawc. & Rendle | Dichaea_morrisii_trp | Epidendroideae | Cymbidieae | Zygopetalinae | Panama | Zhang et al. (2023) |
| *Eriopsis sceptrum* Rchb.f. & Warsz. | Eriopsis_sceptrum_trp | Epidendroideae | Cymbidieae | Eriopsidinae | — | Zhang et al. (2023) |
| *Gongora rufescens* Jenny | Gongora_rufescens_trp | Epidendroideae | Cymbidieae | Stanhopeinae | — | Zhang et al. (2023) |
| *Houlletia tigrina* (Linden) Lindl. | Houlletia_tigrina_trp | Epidendroideae | Cymbidieae | Stanhopeinae | — | Zhang et al. (2023) |
| *Ida* (*Sudamerlycaste*) *cobbiana* (B.S.Williams) A.Ryan & Oakeley | Sudamerlycaste_cobbiana_trp | Epidendroideae | Cymbidieae | Maxillariinae | — | Zhang et al. (2023) |
| *Lycomormium fiskei* H.R.Sweet | Lycomormium_fiskei_trp | Epidendroideae | Cymbidieae | Coeliopsidinae | — | Zhang et al. (2023) |
| *Maxillaria buchtienii* Schltr. | Maxillaria_buchtienii_trp | Epidendroideae | Cymbidieae | Maxillariinae | Bolivia | Zhang et al. (2023) |
| *Paphinia neudeckeri* Jenny | Paphinia_neudeckeri_trp | Epidendroideae | Cymbidieae | Stanhopeinae | — | Zhang et al. (2023) |
| *Peristeria ephippium* Rchb.f. | Peristeria_ephippium_trp | Epidendroideae | Cymbidieae | Coeliopsidinae | — | Zhang et al. (2023) |
| *Polycycnis aurita* Dressler | Polycycnis_aurita_trp | Epidendroideae | Cymbidieae | Stanhopeinae | — | Zhang et al. (2023) |
| *Soterosanthus shepheardii* (Rolfe) Jenny | Soterosanthus_shepheardii_trp | Epidendroideae | Cymbidieae | Stanhopeinae | — | Zhang et al. (2023) |
| *Stanhopea tricornis* Lindl. | Stanhopea_tricornis_trp | Epidendroideae | Cymbidieae | Stanhopeinae | — | Zhang et al. (2023) |
| *Zygopetalum intermedium* Lodd. ex Lindl. | Zygopetalum_intermedium_trp | Epidendroideae | Cymbidieae | Zygopetalinae | Brazil | Zhang et al. (2023) |

**TABLE S3:**
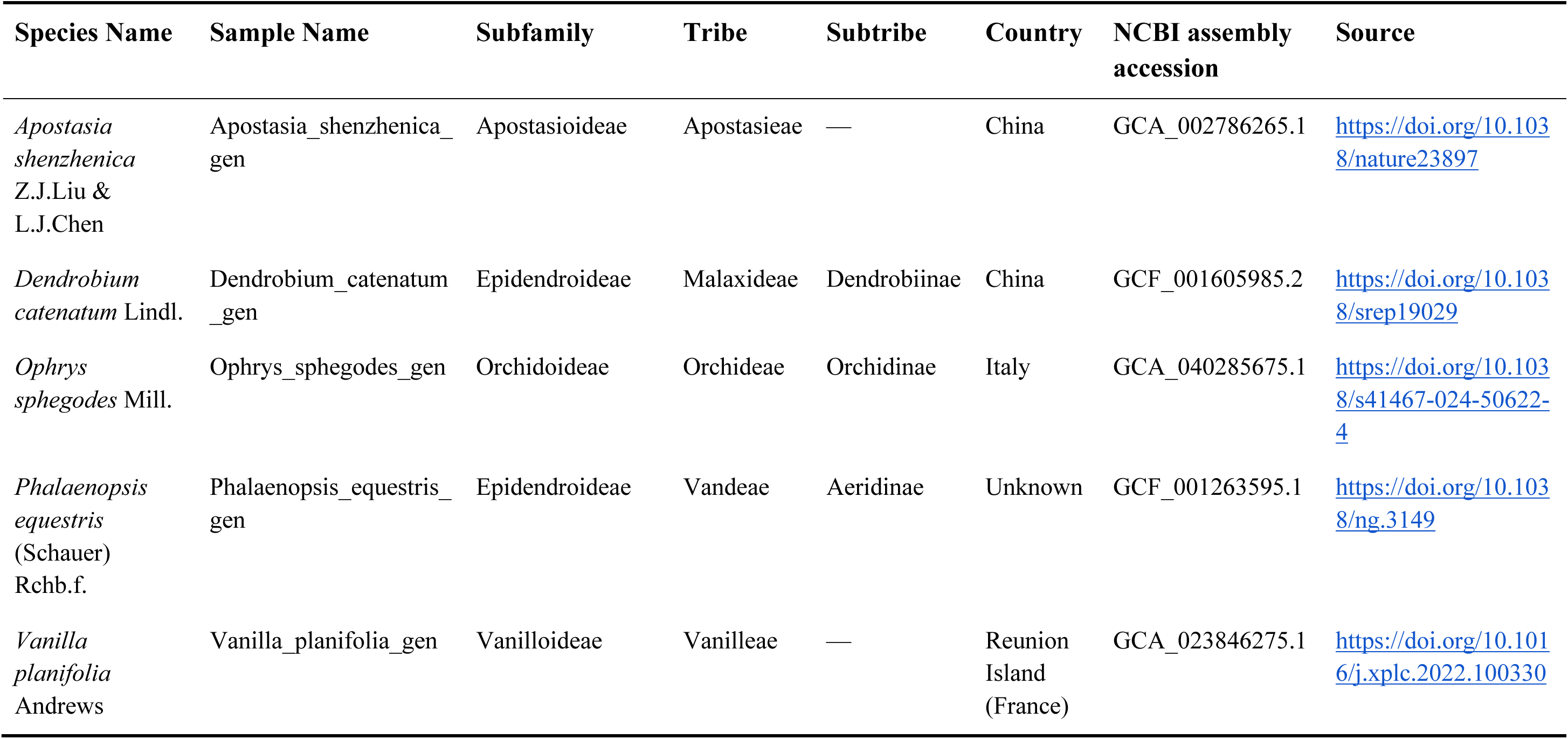
Accession list for outgroup genomes.

**TABLE S4:**
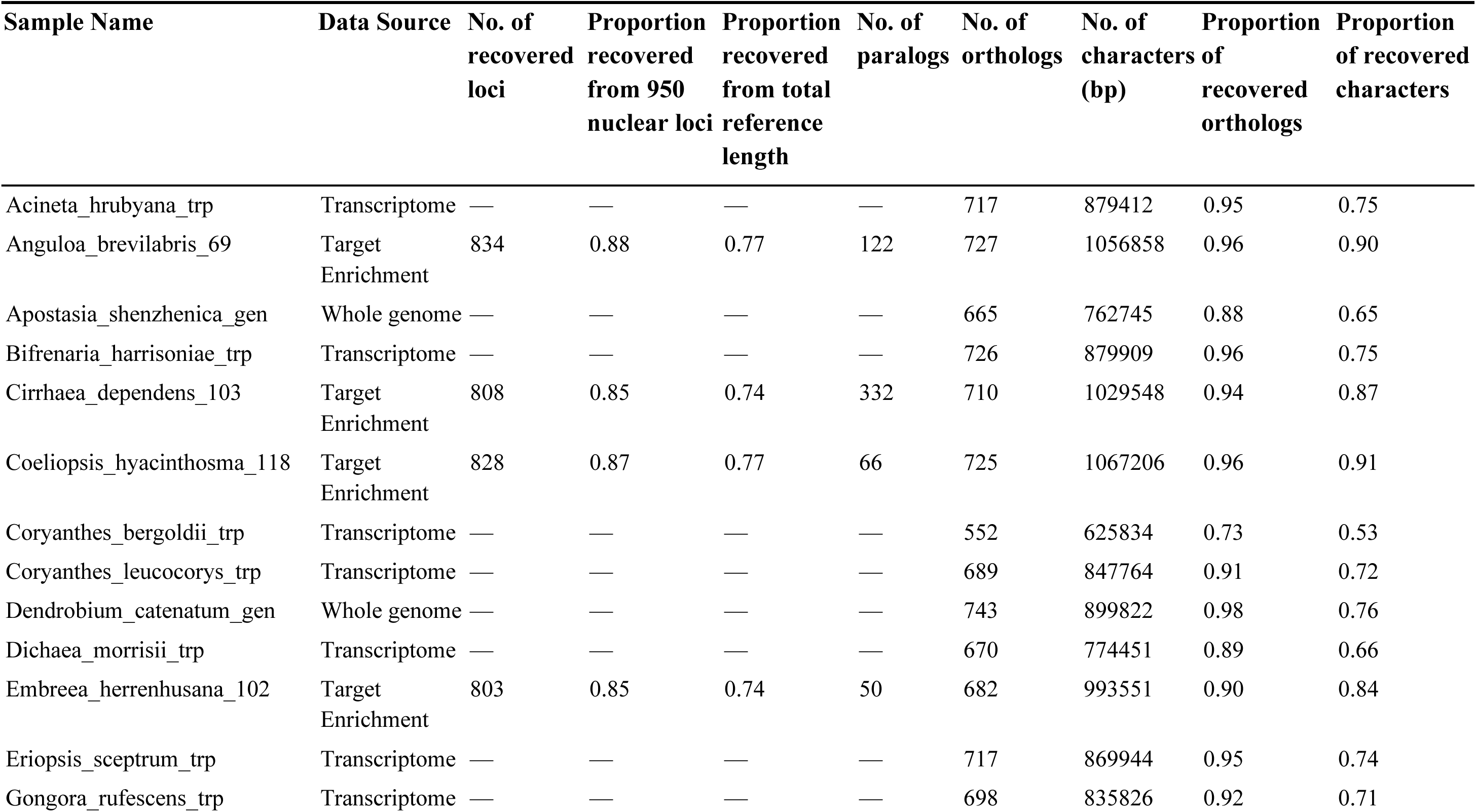
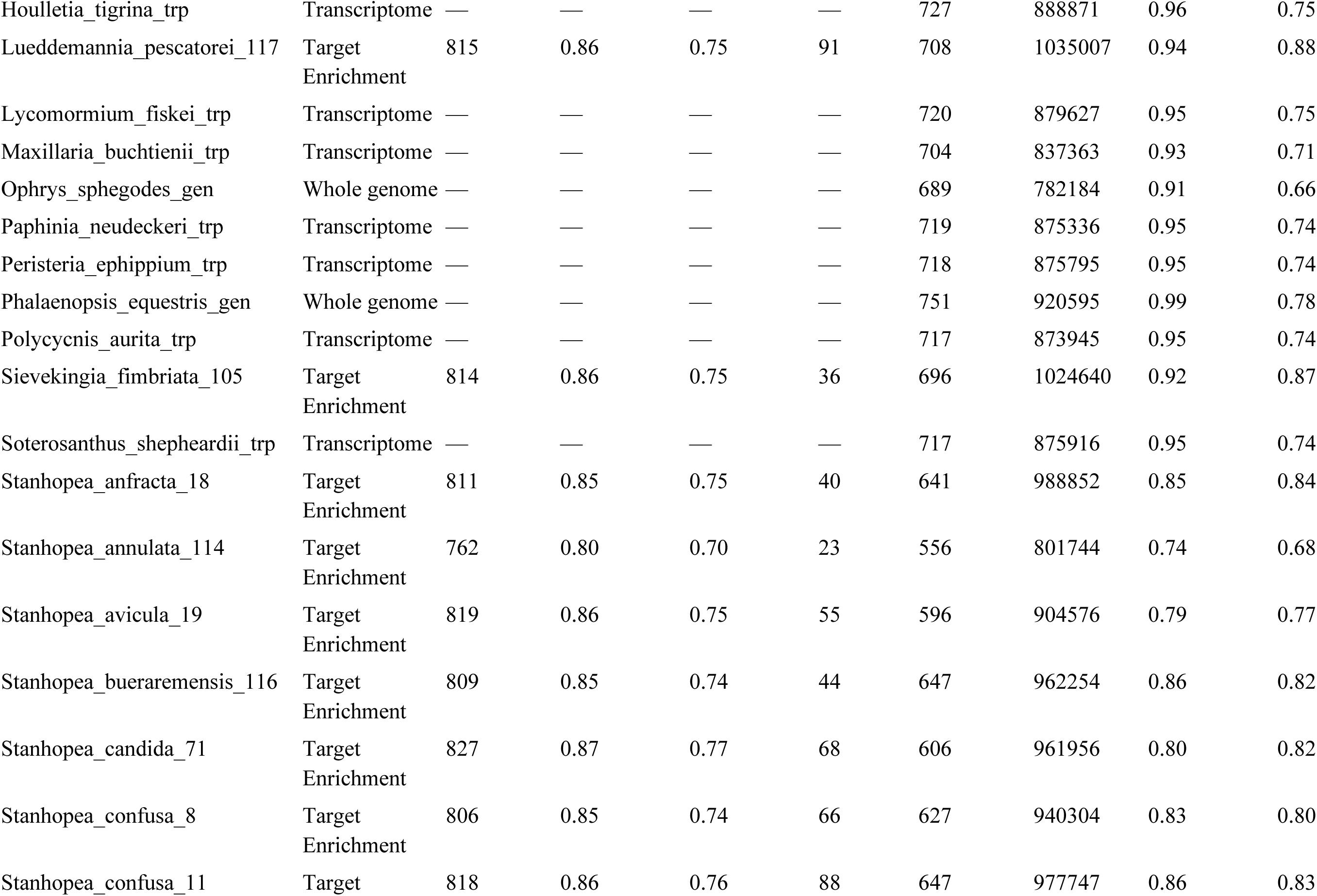
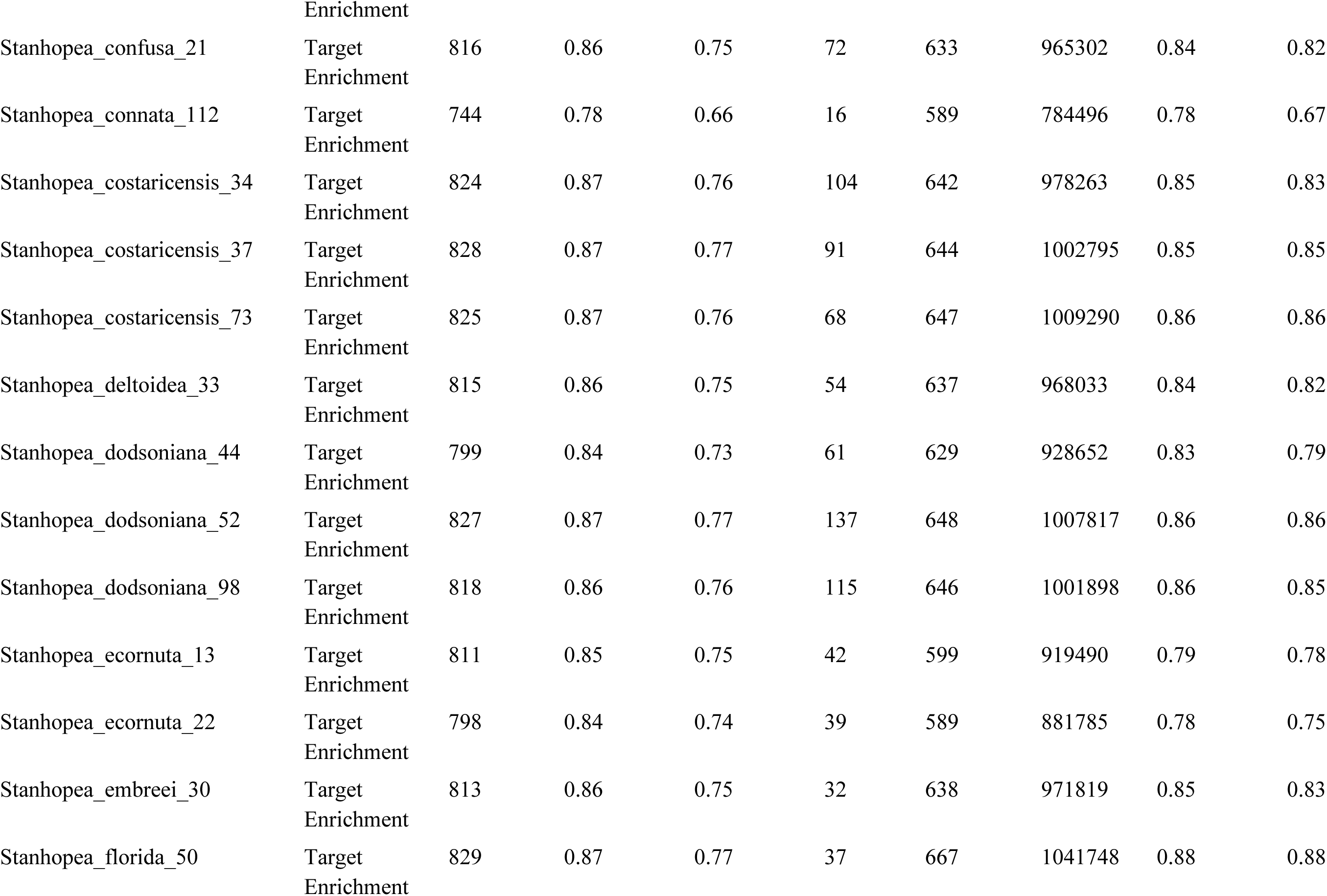
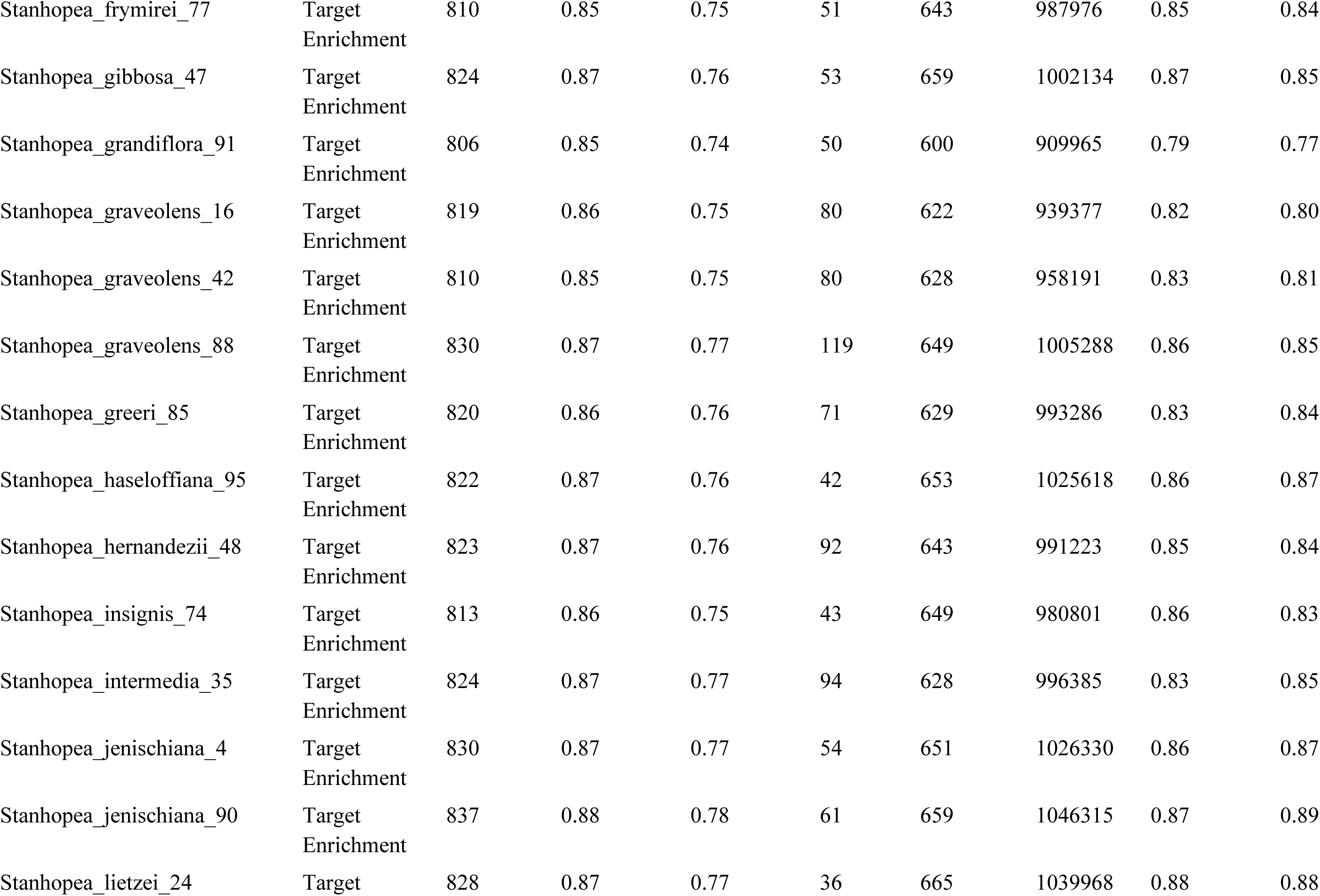
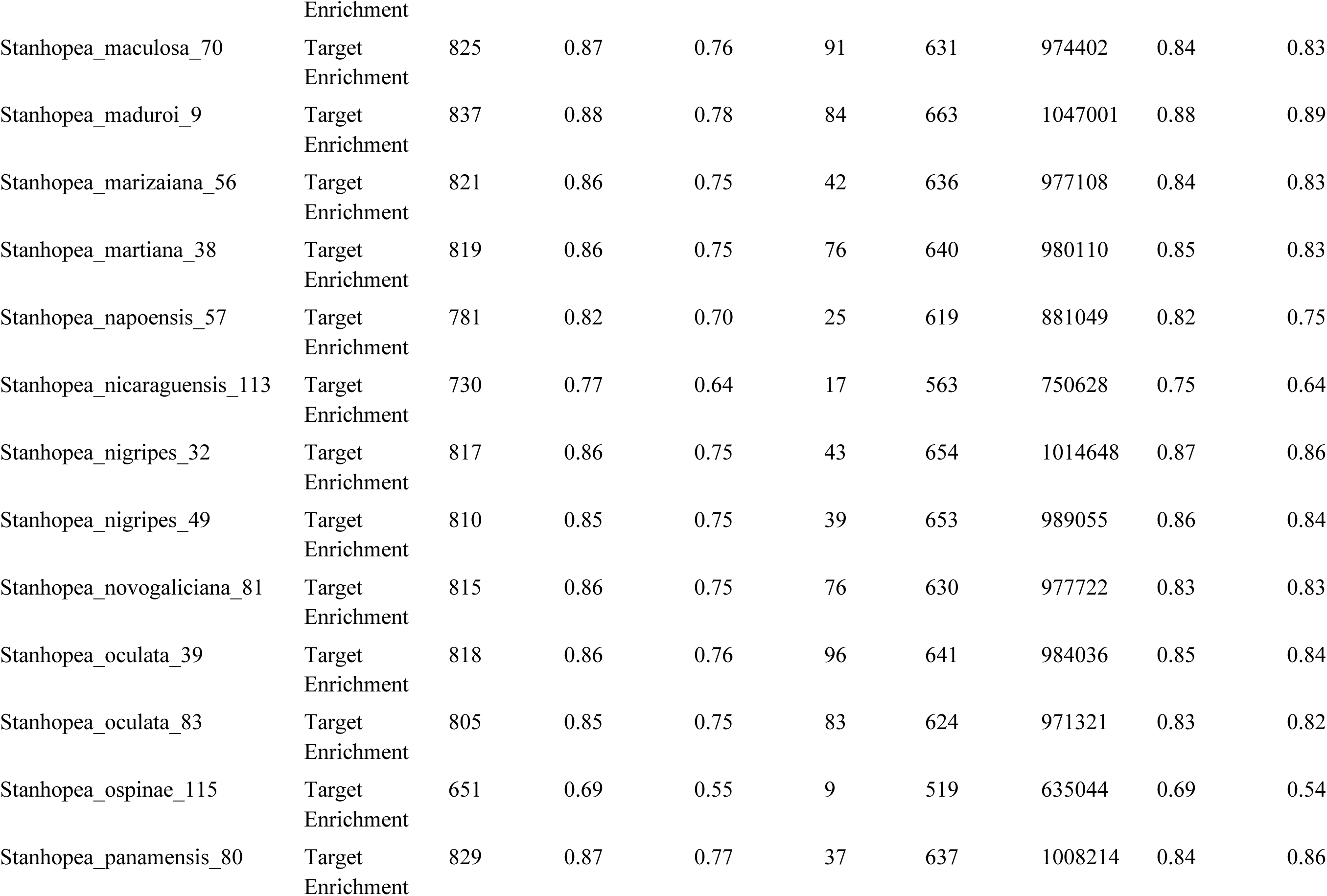
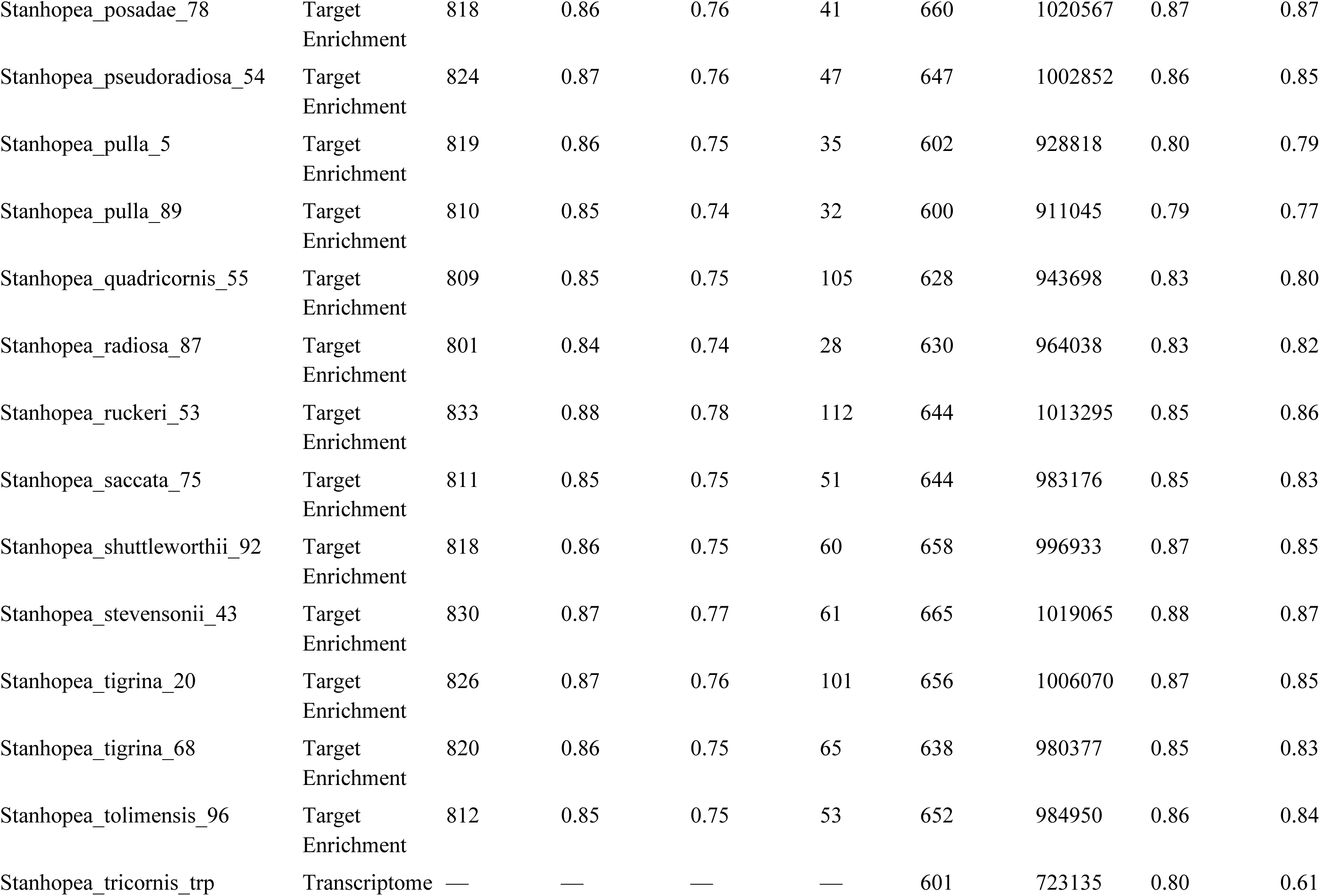
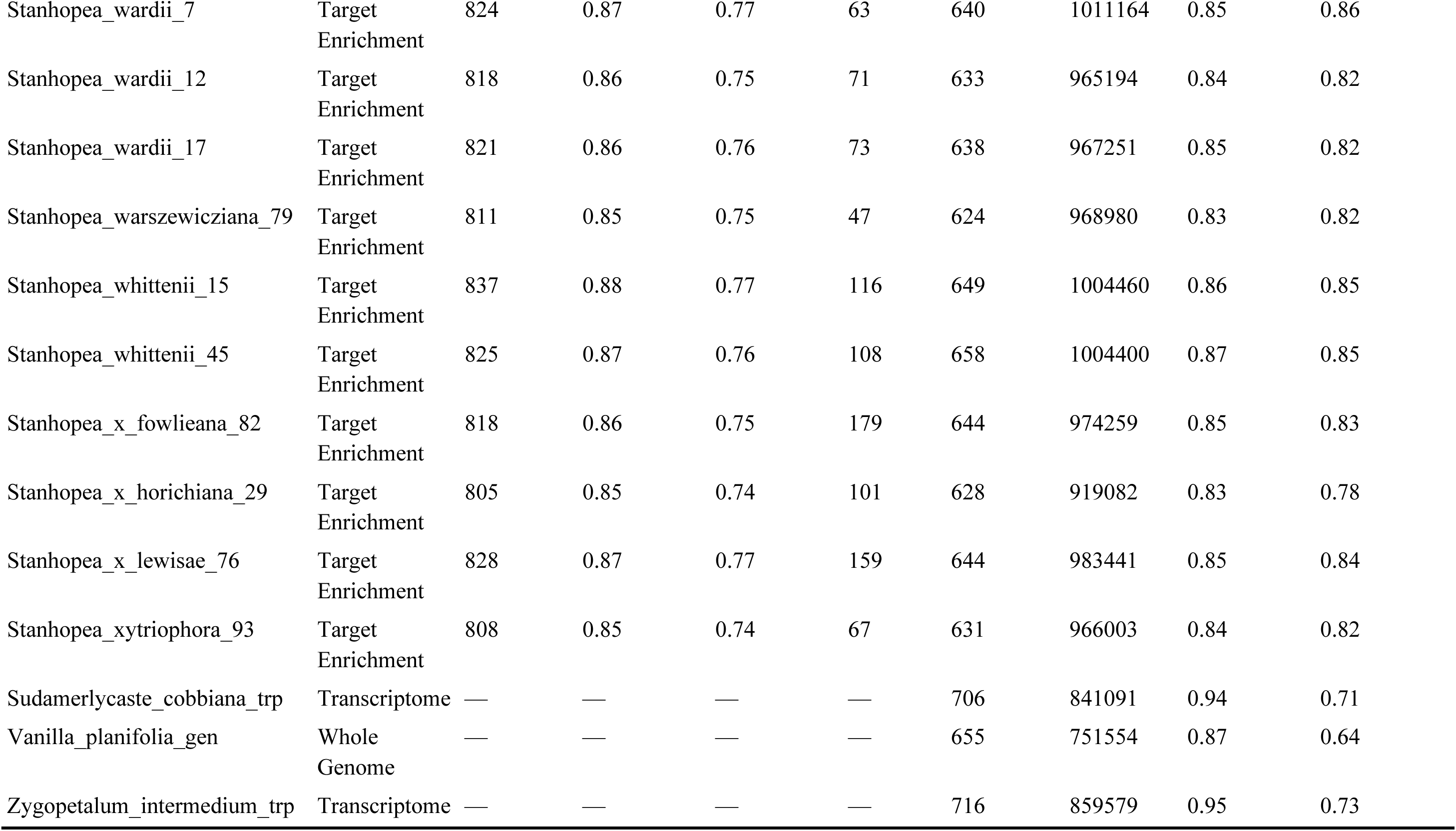
Summary statistics for each specimen, including locus recovery metrics (columns 3–6) and final orthology and character occupancy statistics for the concatenated data set of 755 loci (columns 7–10). The concatenated matrix includes 98 specimens and 1,177,529 aligned columns, with an overall character occupancy of 79.88%.

| **Sample Name** | **Data Source** | **No. of recovered loci** | **Proportion recovered from 950 nuclear loci** | **Proportion recovered from total reference length** | **No. of paralogs** | **No. of orthologs** | **No. of characters (bp)** | **Proportion of recovered orthologs** | **Proportion of recovered characters** |
|---|---|---|---|---|---|---|---|---|---|
| Acineta_hrubyana_trp | Transcriptome | — | — | — | — | 717 | 879412 | 0.95 | 0.75 |
| Anguloa_brevilabris_69 | Target Enrichment | 834 | 0.88 | 0.77 | 122 | 727 | 1056858 | 0.96 | 0.90 |
| Apostasia_shenzhenica_gen | Whole genome | — | — | — | — | 665 | 762745 | 0.88 | 0.65 |
| Bifrenaria_harrisoniae_trp | Transcriptome | — | — | — | — | 726 | 879909 | 0.96 | 0.75 |
| Cirrhaea_dependens_103 | Target Enrichment | 808 | 0.85 | 0.74 | 332 | 710 | 1029548 | 0.94 | 0.87 |
| Coeliopsis_hyacinthosma_118 | Target Enrichment | 828 | 0.87 | 0.77 | 66 | 725 | 1067206 | 0.96 | 0.91 |
| Coryanthes_bergoldii_trp | Transcriptome | — | — | — | — | 552 | 625834 | 0.73 | 0.53 |
| Coryanthes_leucocorys_trp | Transcriptome | — | — | — | — | 689 | 847764 | 0.91 | 0.72 |
| Dendrobium_catenatum_gen | Whole genome | — | — | — | — | 743 | 899822 | 0.98 | 0.76 |
| Dichaea_morrisii_trp | Transcriptome | — | — | — | — | 670 | 774451 | 0.89 | 0.66 |
| Embreea_herrenhusana_102 | Target Enrichment | 803 | 0.85 | 0.74 | 50 | 682 | 993551 | 0.90 | 0.84 |
| Eriopsis_sceptrum_trp | Transcriptome | — | — | — | — | 717 | 869944 | 0.95 | 0.74 |
| Gongora_rufescens_trp | Transcriptome | — | — | — | — | 698 | 835826 | 0.92 | 0.71 |
| Houlletia_tigrina_trp | Transcriptome | — | — | — | — | 727 | 888871 | 0.96 | 0.75 |
| Lueddemannia_pescatorei_117 | Target Enrichment | 815 | 0.86 | 0.75 | 91 | 708 | 1035007 | 0.94 | 0.88 |
| Lycomormium_fiskei_trp | Transcriptome | — | — | — | — | 720 | 879627 | 0.95 | 0.75 |
| Maxillaria_buchtienii_trp | Transcriptome | — | — | — | — | 704 | 837363 | 0.93 | 0.71 |
| Ophrys_sphegodes_gen | Whole genome | — | — | — | — | 689 | 782184 | 0.91 | 0.66 |
| Paphinia_neudeckeri_trp | Transcriptome | — | — | — | — | 719 | 875336 | 0.95 | 0.74 |
| Peristeria_ephippium_trp | Transcriptome | — | — | — | — | 718 | 875795 | 0.95 | 0.74 |
| Phalaenopsis_equestris_gen | Whole genome | — | — | — | — | 751 | 920595 | 0.99 | 0.78 |
| Polycycnis_aurita_trp | Transcriptome | — | — | — | — | 717 | 873945 | 0.95 | 0.74 |
| Sievekingia_fimbriata_105 | Target Enrichment | 814 | 0.86 | 0.75 | 36 | 696 | 1024640 | 0.92 | 0.87 |
| Soterosanthus_shepheardii_trp | Transcriptome | — | — | — | — | 717 | 875916 | 0.95 | 0.74 |
| Stanhopea_anfracta_18 | Target Enrichment | 811 | 0.85 | 0.75 | 40 | 641 | 988852 | 0.85 | 0.84 |
| Stanhopea_annulata_114 | Target Enrichment | 762 | 0.80 | 0.70 | 23 | 556 | 801744 | 0.74 | 0.68 |
| Stanhopea_avicula_19 | Target Enrichment | 819 | 0.86 | 0.75 | 55 | 596 | 904576 | 0.79 | 0.77 |
| Stanhopea_bueraremensis_116 | Target Enrichment | 809 | 0.85 | 0.74 | 44 | 647 | 962254 | 0.86 | 0.82 |
| Stanhopea_candida_71 | Target Enrichment | 827 | 0.87 | 0.77 | 68 | 606 | 961956 | 0.80 | 0.82 |
| Stanhopea_confusa_8 | Target Enrichment | 806 | 0.85 | 0.74 | 66 | 627 | 940304 | 0.83 | 0.80 |
| Stanhopea_confusa_11 | Target Enrichment | 818 | 0.86 | 0.76 | 88 | 647 | 977747 | 0.86 | 0.83 |
| Stanhopea_confusa_21 | Target Enrichment | 816 | 0.86 | 0.75 | 72 | 633 | 965302 | 0.84 | 0.82 |
| Stanhopea_connata_112 | Target Enrichment | 744 | 0.78 | 0.66 | 16 | 589 | 784496 | 0.78 | 0.67 |
| Stanhopea_costaricensis_34 | Target Enrichment | 824 | 0.87 | 0.76 | 104 | 642 | 978263 | 0.85 | 0.83 |
| Stanhopea_costaricensis_37 | Target Enrichment | 828 | 0.87 | 0.77 | 91 | 644 | 1002795 | 0.85 | 0.85 |
| Stanhopea_costaricensis_73 | Target Enrichment | 825 | 0.87 | 0.76 | 68 | 647 | 1009290 | 0.86 | 0.86 |
| Stanhopea_deltoidea_33 | Target Enrichment | 815 | 0.86 | 0.75 | 54 | 637 | 968033 | 0.84 | 0.82 |
| Stanhopea_dodsoniana_44 | Target Enrichment | 799 | 0.84 | 0.73 | 61 | 629 | 928652 | 0.83 | 0.79 |
| Stanhopea_dodsoniana_52 | Target Enrichment | 827 | 0.87 | 0.77 | 137 | 648 | 1007817 | 0.86 | 0.86 |
| Stanhopea_dodsoniana_98 | Target Enrichment | 818 | 0.86 | 0.76 | 115 | 646 | 1001898 | 0.86 | 0.85 |
| Stanhopea_ecornuta_13 | Target Enrichment | 811 | 0.85 | 0.75 | 42 | 599 | 919490 | 0.79 | 0.78 |
| Stanhopea_ecornuta_22 | Target Enrichment | 798 | 0.84 | 0.74 | 39 | 589 | 881785 | 0.78 | 0.75 |
| Stanhopea_embreei_30 | Target Enrichment | 813 | 0.86 | 0.75 | 32 | 638 | 971819 | 0.85 | 0.83 |
| Stanhopea_florida_50 | Target Enrichment | 829 | 0.87 | 0.77 | 37 | 667 | 1041748 | 0.88 | 0.88 |
| Stanhopea_frymirei_77 | Target Enrichment | 810 | 0.85 | 0.75 | 51 | 643 | 987976 | 0.85 | 0.84 |
| Stanhopea_gibbosa_47 | Target Enrichment | 824 | 0.87 | 0.76 | 53 | 659 | 1002134 | 0.87 | 0.85 |
| Stanhopea_grandiflora_91 | Target Enrichment | 806 | 0.85 | 0.74 | 50 | 600 | 909965 | 0.79 | 0.77 |
| Stanhopea_graveolens_16 | Target Enrichment | 819 | 0.86 | 0.75 | 80 | 622 | 939377 | 0.82 | 0.80 |
| Stanhopea_graveolens_42 | Target Enrichment | 810 | 0.85 | 0.75 | 80 | 628 | 958191 | 0.83 | 0.81 |
| Stanhopea_graveolens_88 | Target Enrichment | 830 | 0.87 | 0.77 | 119 | 649 | 1005288 | 0.86 | 0.85 |
| Stanhopea_greeri_85 | Target Enrichment | 820 | 0.86 | 0.76 | 71 | 629 | 993286 | 0.83 | 0.84 |
| Stanhopea_haseloffiana_95 | Target Enrichment | 822 | 0.87 | 0.76 | 42 | 653 | 1025618 | 0.86 | 0.87 |
| Stanhopea_hernandezii_48 | Target Enrichment | 823 | 0.87 | 0.76 | 92 | 643 | 991223 | 0.85 | 0.84 |
| Stanhopea_insignis_74 | Target Enrichment | 813 | 0.86 | 0.75 | 43 | 649 | 980801 | 0.86 | 0.83 |
| Stanhopea_intermedia_35 | Target Enrichment | 824 | 0.87 | 0.77 | 94 | 628 | 996385 | 0.83 | 0.85 |
| Stanhopea_jenischiana_4 | Target Enrichment | 830 | 0.87 | 0.77 | 54 | 651 | 1026330 | 0.86 | 0.87 |
| Stanhopea_jenischiana_90 | Target Enrichment | 837 | 0.88 | 0.78 | 61 | 659 | 1046315 | 0.87 | 0.89 |
| Stanhopea_lietzei_24 | Target Enrichment | 828 | 0.87 | 0.77 | 36 | 665 | 1039968 | 0.88 | 0.88 |
| Stanhopea_maculosa_70 | Target Enrichment | 825 | 0.87 | 0.76 | 91 | 631 | 974402 | 0.84 | 0.83 |
| Stanhopea_maduroi_9 | Target Enrichment | 837 | 0.88 | 0.78 | 84 | 663 | 1047001 | 0.88 | 0.89 |
| Stanhopea_marizaiana_56 | Target Enrichment | 821 | 0.86 | 0.75 | 42 | 636 | 977108 | 0.84 | 0.83 |
| Stanhopea_martiana_38 | Target Enrichment | 819 | 0.86 | 0.75 | 76 | 640 | 980110 | 0.85 | 0.83 |
| Stanhopea_napoensis_57 | Target Enrichment | 781 | 0.82 | 0.70 | 25 | 619 | 881049 | 0.82 | 0.75 |
| Stanhopea_nicaraguensis_113 | Target Enrichment | 730 | 0.77 | 0.64 | 17 | 563 | 750628 | 0.75 | 0.64 |
| Stanhopea_nigripes_32 | Target Enrichment | 817 | 0.86 | 0.75 | 43 | 654 | 1014648 | 0.87 | 0.86 |
| Stanhopea_nigripes_49 | Target Enrichment | 810 | 0.85 | 0.75 | 39 | 653 | 989055 | 0.86 | 0.84 |
| Stanhopea_novogaliciana_81 | Target Enrichment | 815 | 0.86 | 0.75 | 76 | 630 | 977722 | 0.83 | 0.83 |
| Stanhopea_oculata_39 | Target Enrichment | 818 | 0.86 | 0.76 | 96 | 641 | 984036 | 0.85 | 0.84 |
| Stanhopea_oculata_83 | Target Enrichment | 805 | 0.85 | 0.75 | 83 | 624 | 971321 | 0.83 | 0.82 |
| Stanhopea_ospinae_115 | Target Enrichment | 651 | 0.69 | 0.55 | 9 | 519 | 635044 | 0.69 | 0.54 |
| Stanhopea_panamensis_80 | Target Enrichment | 829 | 0.87 | 0.77 | 37 | 637 | 1008214 | 0.84 | 0.86 |
| Stanhopea_posadae_78 | Target Enrichment | 818 | 0.86 | 0.76 | 41 | 660 | 1020567 | 0.87 | 0.87 |
| Stanhopea_pseudoradiosa_54 | Target Enrichment | 824 | 0.87 | 0.76 | 47 | 647 | 1002852 | 0.86 | 0.85 |
| Stanhopea_pulla_5 | Target Enrichment | 819 | 0.86 | 0.75 | 35 | 602 | 928818 | 0.80 | 0.79 |
| Stanhopea_pulla_89 | Target Enrichment | 810 | 0.85 | 0.74 | 32 | 600 | 911045 | 0.79 | 0.77 |
| Stanhopea_quadricornis_55 | Target Enrichment | 809 | 0.85 | 0.75 | 105 | 628 | 943698 | 0.83 | 0.80 |
| Stanhopea_radiosa_87 | Target Enrichment | 801 | 0.84 | 0.74 | 28 | 630 | 964038 | 0.83 | 0.82 |
| Stanhopea_ruckeri_53 | Target Enrichment | 833 | 0.88 | 0.78 | 112 | 644 | 1013295 | 0.85 | 0.86 |
| Stanhopea_saccata_75 | Target Enrichment | 811 | 0.85 | 0.75 | 51 | 644 | 983176 | 0.85 | 0.83 |
| Stanhopea_shuttleworthii_92 | Target Enrichment | 818 | 0.86 | 0.75 | 60 | 658 | 996933 | 0.87 | 0.85 |
| Stanhopea_stevensonii_43 | Target Enrichment | 830 | 0.87 | 0.77 | 61 | 665 | 1019065 | 0.88 | 0.87 |
| Stanhopea_tigrina_20 | Target Enrichment | 826 | 0.87 | 0.76 | 101 | 656 | 1006070 | 0.87 | 0.85 |
| Stanhopea_tigrina_68 | Target Enrichment | 820 | 0.86 | 0.75 | 65 | 638 | 980377 | 0.85 | 0.83 |
| Stanhopea_tolimensis_96 | Target Enrichment | 812 | 0.85 | 0.75 | 53 | 652 | 984950 | 0.86 | 0.84 |
| Stanhopea_tricornis_trp | Transcriptome | — | — | — | — | 601 | 723135 | 0.80 | 0.61 |
| Stanhopea_wardii_7 | Target Enrichment | 824 | 0.87 | 0.77 | 63 | 640 | 1011164 | 0.85 | 0.86 |
| Stanhopea_wardii_12 | Target Enrichment | 818 | 0.86 | 0.75 | 71 | 633 | 965194 | 0.84 | 0.82 |
| Stanhopea_wardii_17 | Target Enrichment | 821 | 0.86 | 0.76 | 73 | 638 | 967251 | 0.85 | 0.82 |
| Stanhopea_warszewicziana_79 | Target Enrichment | 811 | 0.85 | 0.75 | 47 | 624 | 968980 | 0.83 | 0.82 |
| Stanhopea_whittenii_15 | Target Enrichment | 837 | 0.88 | 0.77 | 116 | 649 | 1004460 | 0.86 | 0.85 |
| Stanhopea_whittenii_45 | Target Enrichment | 825 | 0.87 | 0.76 | 108 | 658 | 1004400 | 0.87 | 0.85 |
| Stanhopea_x_fowlieana_82 | Target Enrichment | 818 | 0.86 | 0.75 | 179 | 644 | 974259 | 0.85 | 0.83 |
| Stanhopea_x_horichiana_29 | Target Enrichment | 805 | 0.85 | 0.74 | 101 | 628 | 919082 | 0.83 | 0.78 |
| Stanhopea_x_lewisae_76 | Target Enrichment | 828 | 0.87 | 0.77 | 159 | 644 | 983441 | 0.85 | 0.84 |
| Stanhopea_xytriophora_93 | Target Enrichment | 808 | 0.85 | 0.74 | 67 | 631 | 966003 | 0.84 | 0.82 |
| Sudamerlycaste_cobbiana_trp | Transcriptome | — | — | — | — | 706 | 841091 | 0.94 | 0.71 |
| Vanilla_planifolia_gen | Whole Genome | — | — | — | — | 655 | 751554 | 0.87 | 0.64 |
| Zygopetalum_intermedium_trp | Transcriptome | — | — | — | — | 716 | 859579 | 0.95 | 0.73 |

**FIG. S1:**
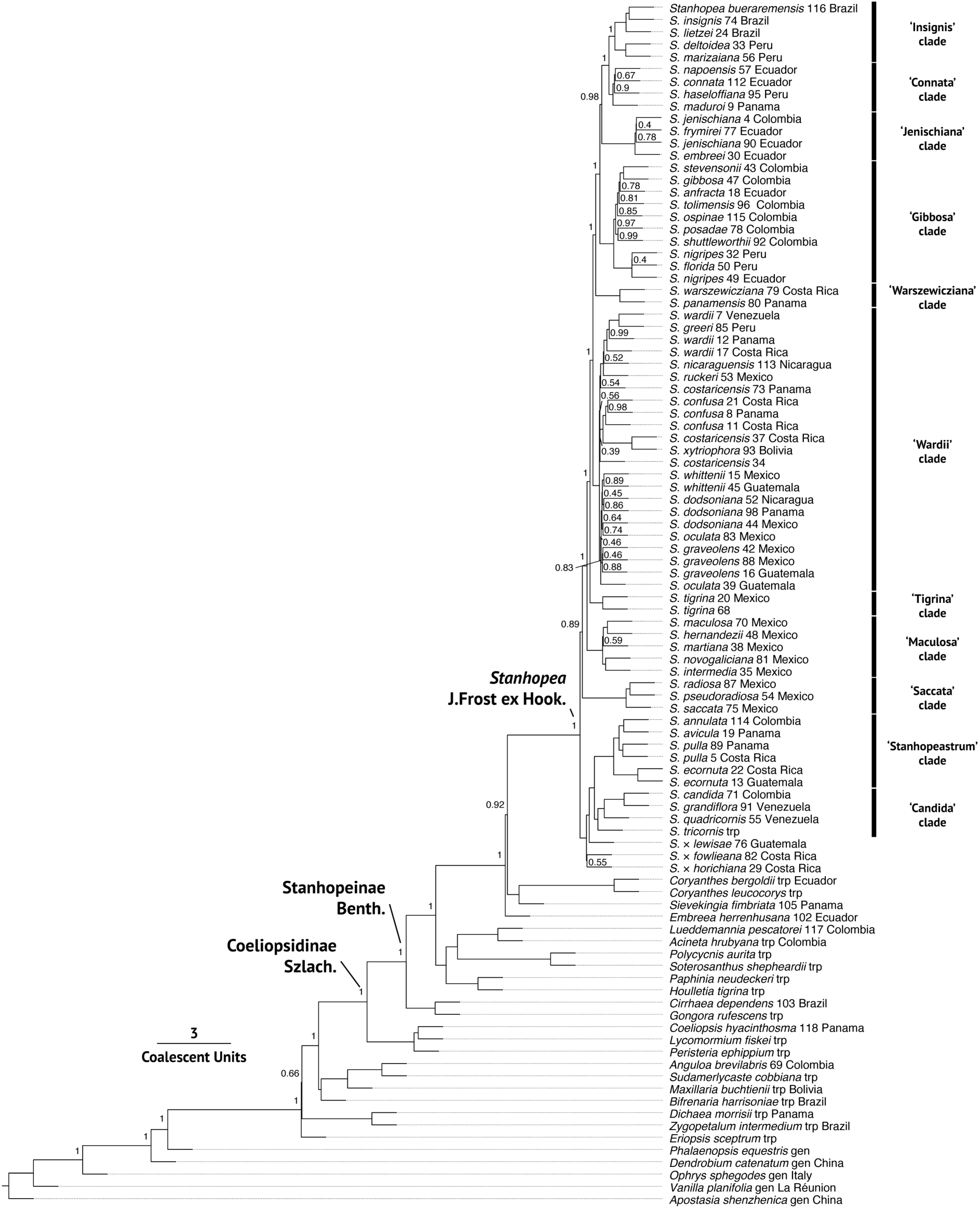
Coalescent-based species tree of *Stanhopea* inferred from 755 nuclear ortholog loci using wASTRAL, depicting all samples included in this study. Internal branch lengths are in coalescent units. Displayed node support values are local posterior probabilities (LPP). Tip labels comprise the taxon name, sample identifier, and country of origin, where available. The labels ‘trp’ and ‘gen’ denote transcriptome data from Zhang et al. (2023) and reference-genome data, respectively. Bars on the right highlight the eleven clades identified in this study, as in Fig. 3. Labels on the left mark the subtribes Coeliopsidinae and Stanhopeinae and the genus *Stanhopea*.

**FIG. S2:**
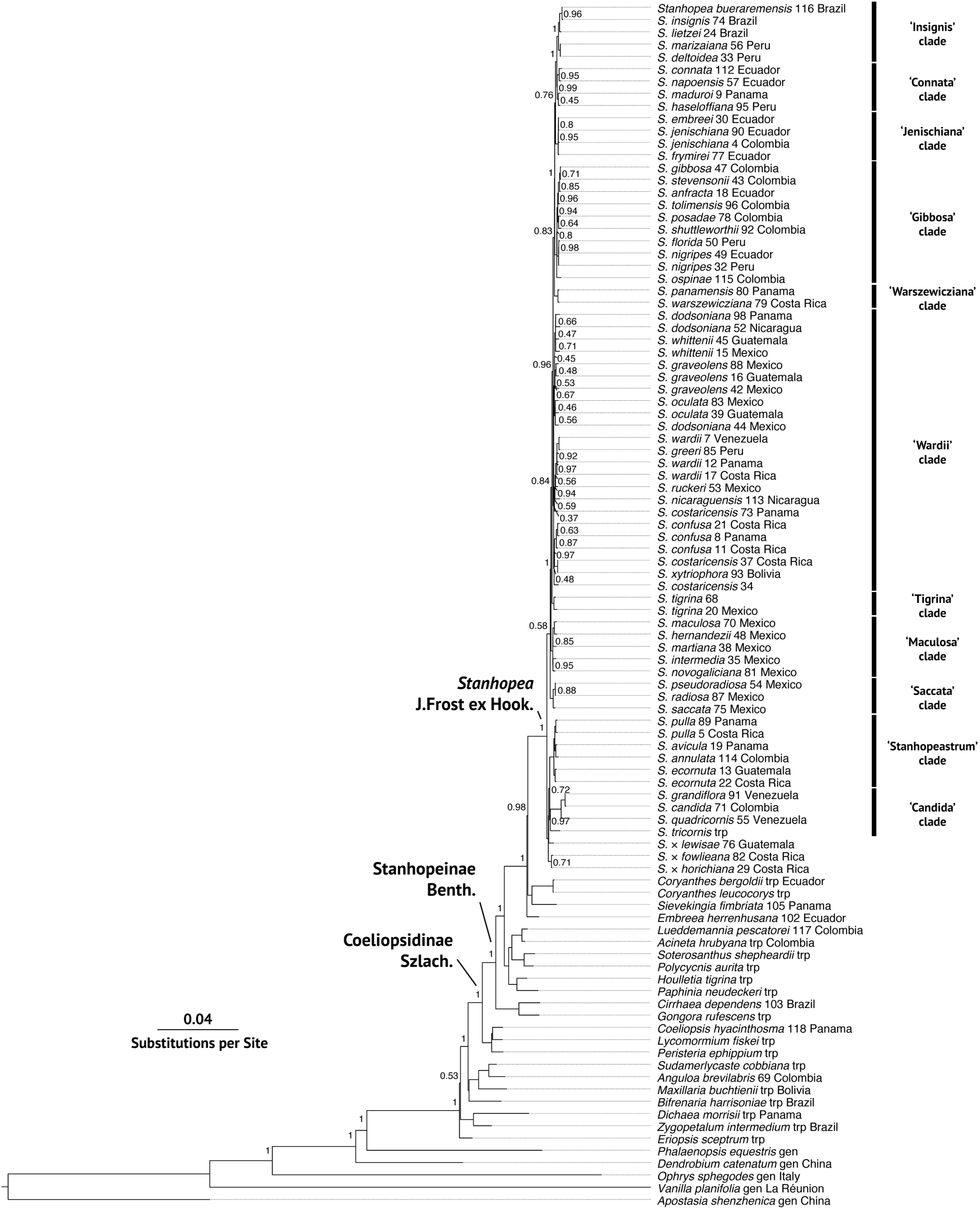
Coalescent-based species tree of *Stanhopea* inferred from 947 nuclear homologous loci using ASTRAL-Pro, depicting all samples included in this study. Branch lengths are in substitutions per site. Displayed node support values are local posterior probabilities (LPPs). Tip labels comprise the taxon name, sample identifier, and country of origin, where available. The labels ‘trp’ and ‘gen’ denote transcriptome data from Zhang et al. (2023) and reference-genome data, respectively. Bars on the right highlight the eleven clades identified in this study, as in Fig. 3. Labels to the left mark the subtribes Coeliopsidinae and Stanhopeinae and the genus *Stanhopea*.

**FIG. S3:**
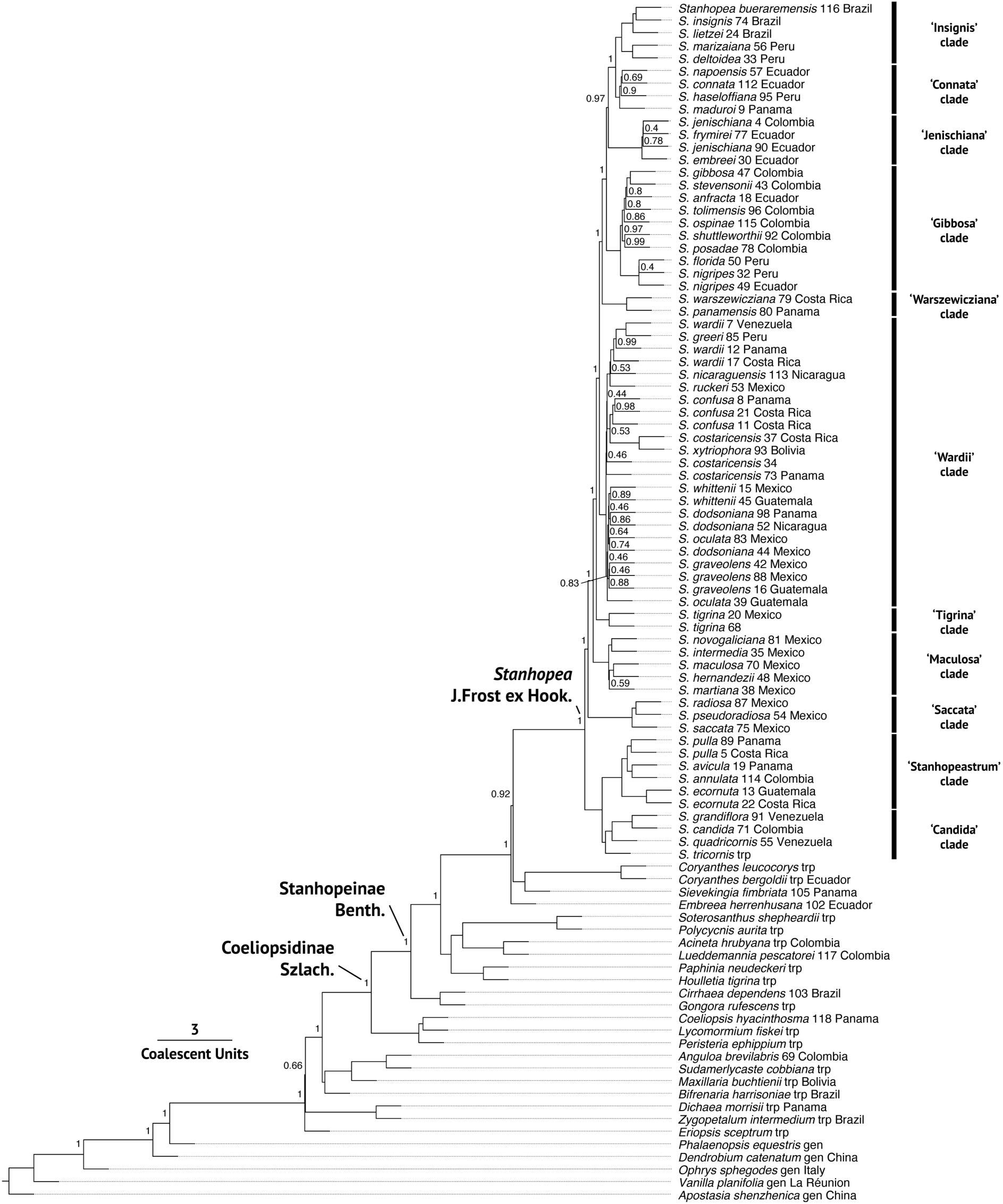
Coalescent-based species tree of *Stanhopea* inferred from 755 nuclear ortholog loci using wASTRAL after excluding the putative natural hybrids *S*. × *fowlieana*, *S*. × *horichiana*, and *S*. × *lewisae*. Internal branch lengths are in coalescent units. Displayed node support values are local posterior probabilities (LPP). Tip labels comprise the taxon name, sample identifier, and country of origin, where available. The labels ‘trp’ and ‘gen’ denote transcriptome data from Zhang et al. (2023) and reference-genome data, respectively. Bars on the right highlight the eleven clades identified in this study, as in Fig. 3. Labels on the left mark the subtribes Coeliopsidinae and Stanhopeinae and the genus *Stanhopea*

**FIG. S4:**
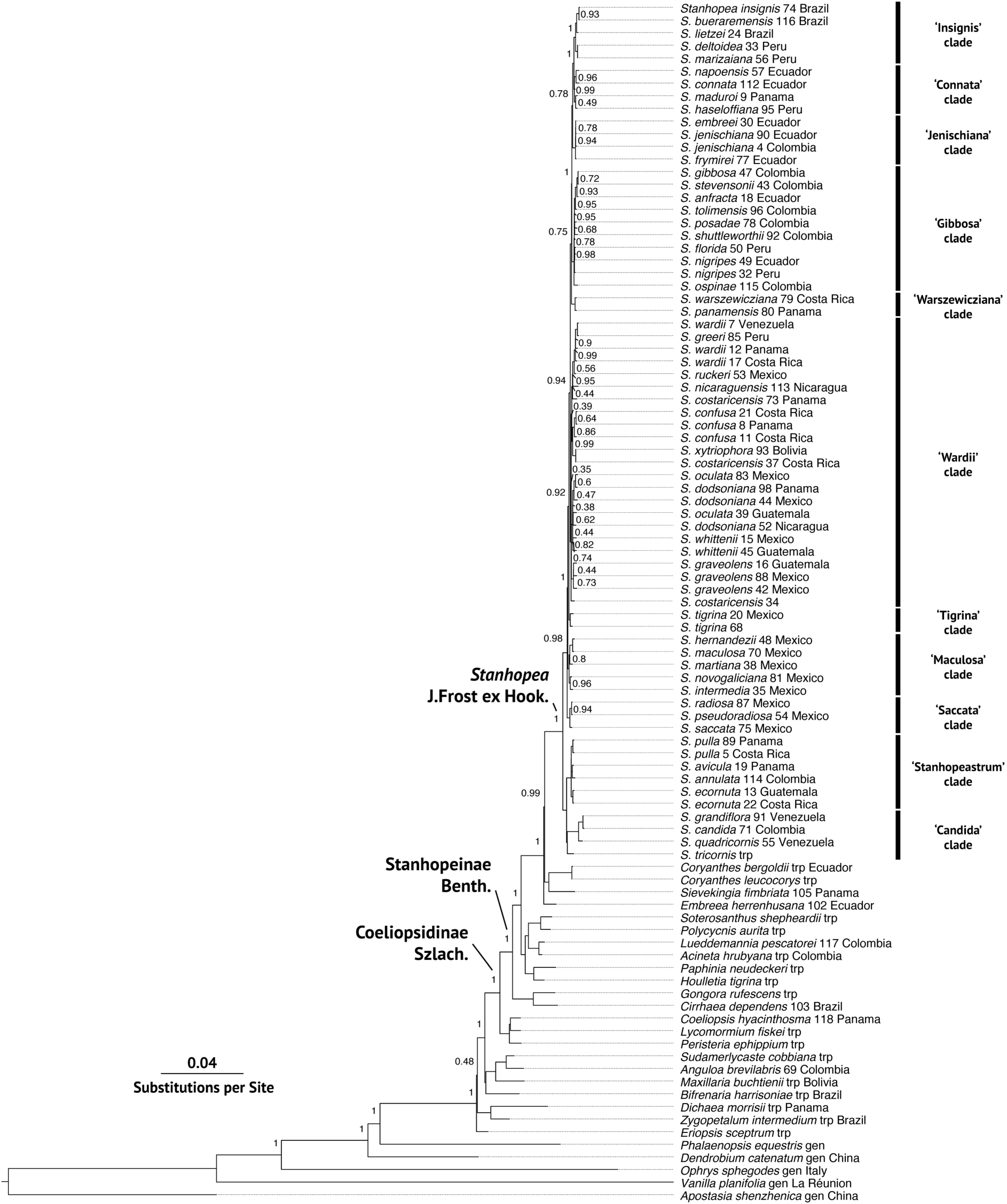
Coalescent-based species tree of *Stanhopea* inferred from 947 nuclear homolog loci using ASTRAL-Pro after excluding the putative natural hybrids *S*. × *fowlieana*, *S*. × *horichiana*, and *S*. × *lewisae*. Branch length is in substitutions per site. Displayed node support values are local posterior probabilities (LPPs). Tip labels comprise the taxon name, sample identifier, and country of origin, where available. The labels ‘trp’ and ‘gen’ denote transcriptome data from Zhang et al. (2023) and reference-genome data, respectively. Bars on the right highlight the eleven clades identified in this study, as in Fig. 3. Labels to the left mark the subtribes Coeliopsidinae and Stanhopeinae and the genus *Stanhopea*

**FIG. S5:**
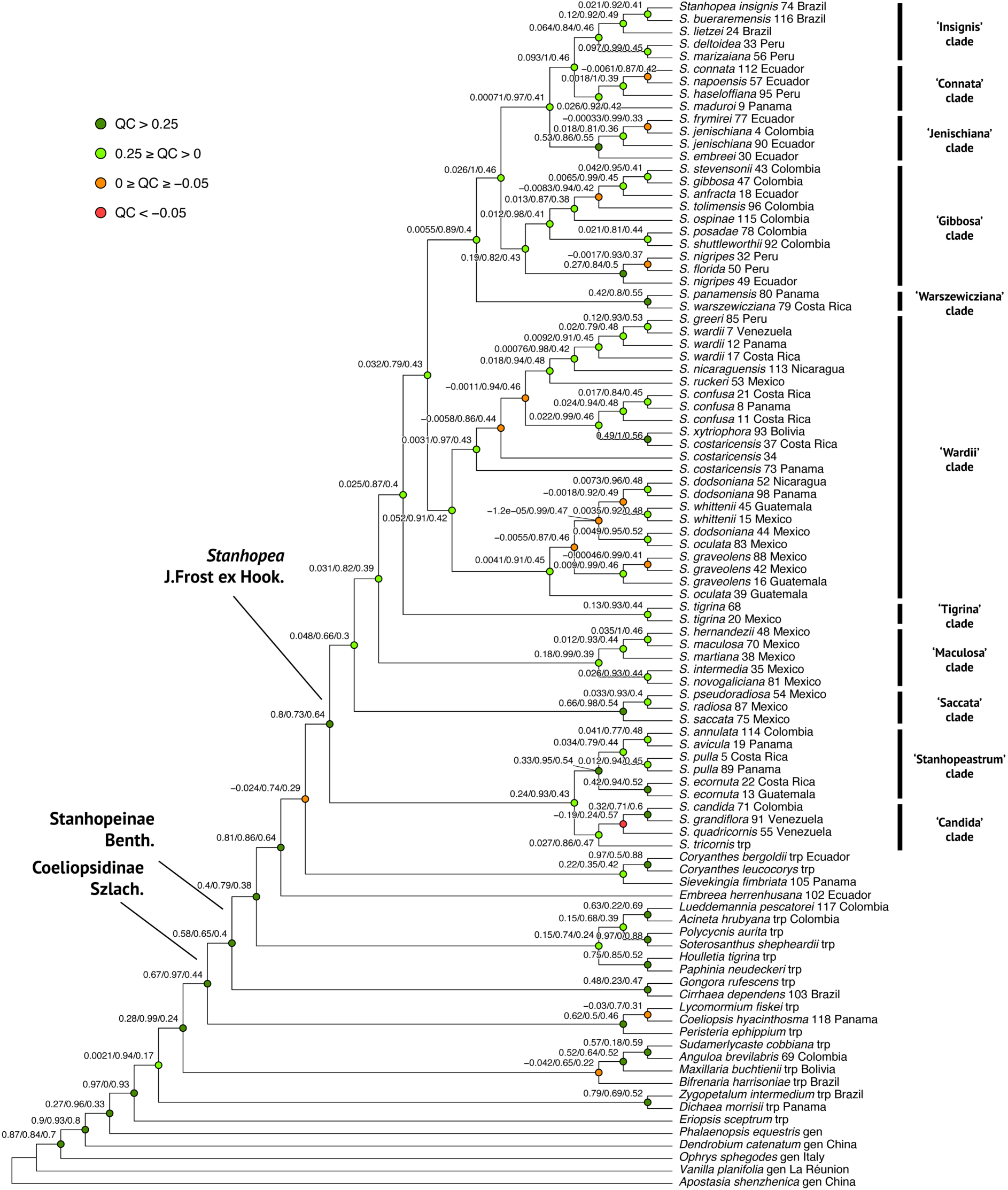
Quartet sampling (QS) analysis on the wASTRAL tree of *Stanhopea* after excluding the putative natural hybrids *S*. × *fowlieana*, *S*. × *horichiana*, and *S*. × *lewisae*. Node labels report Quartet concordance (QC)/Quartet differential (QD)/Quartet informativeness (QI). Node circles are colored according to QC values, as defined in the legend. Tip labels comprise the taxon name, sample identifier, and country of origin, where available. The labels ‘trp’ and ‘gen’ denote transcriptome data from Zhang et al. (2023) and reference-genome data, respectively. Bars on the right highlight the eleven clades identified in this study, as in Fig. 3. Labels to the left mark the subtribes Coeliopsidinae and Stanhopeinae and the genus *Stanhopea*.

**FIG. S6:**
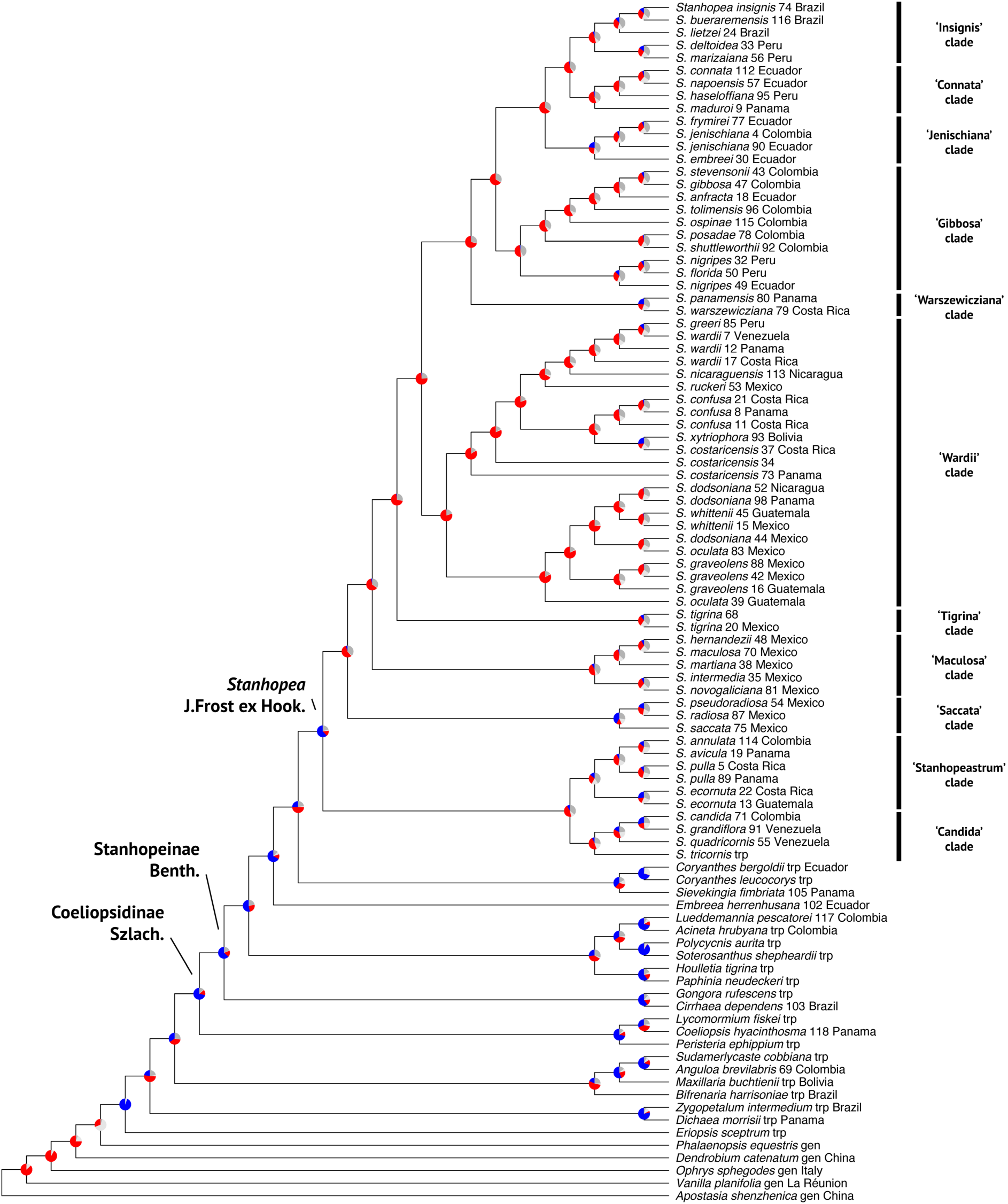
PhyParts analysis on the wASTRAL tree of *Stanhopea* after excluding the putative natural hybrids *S*. × *fowlieana*, *S*. × *horichiana*, and *S*. × *lewisae*. Pie charts show the proportions of concordant (blue), discordant (red), uninformative (dark gray), and missing (light gray) bipartitions. Tip labels comprise the taxon name, sample identifier, and country of origin, where available. The labels ‘trp’ and ‘gen’ denote transcriptome data from Zhang et al. (2023) and reference-genome data, respectively. Bars on the right highlight the eleven clades identified in this study, as in Fig. 3. Labels to the left mark the subtribes Coeliopsidinae and Stanhopeinae and the genus *Stanhopea*.

**FIG. S7:**
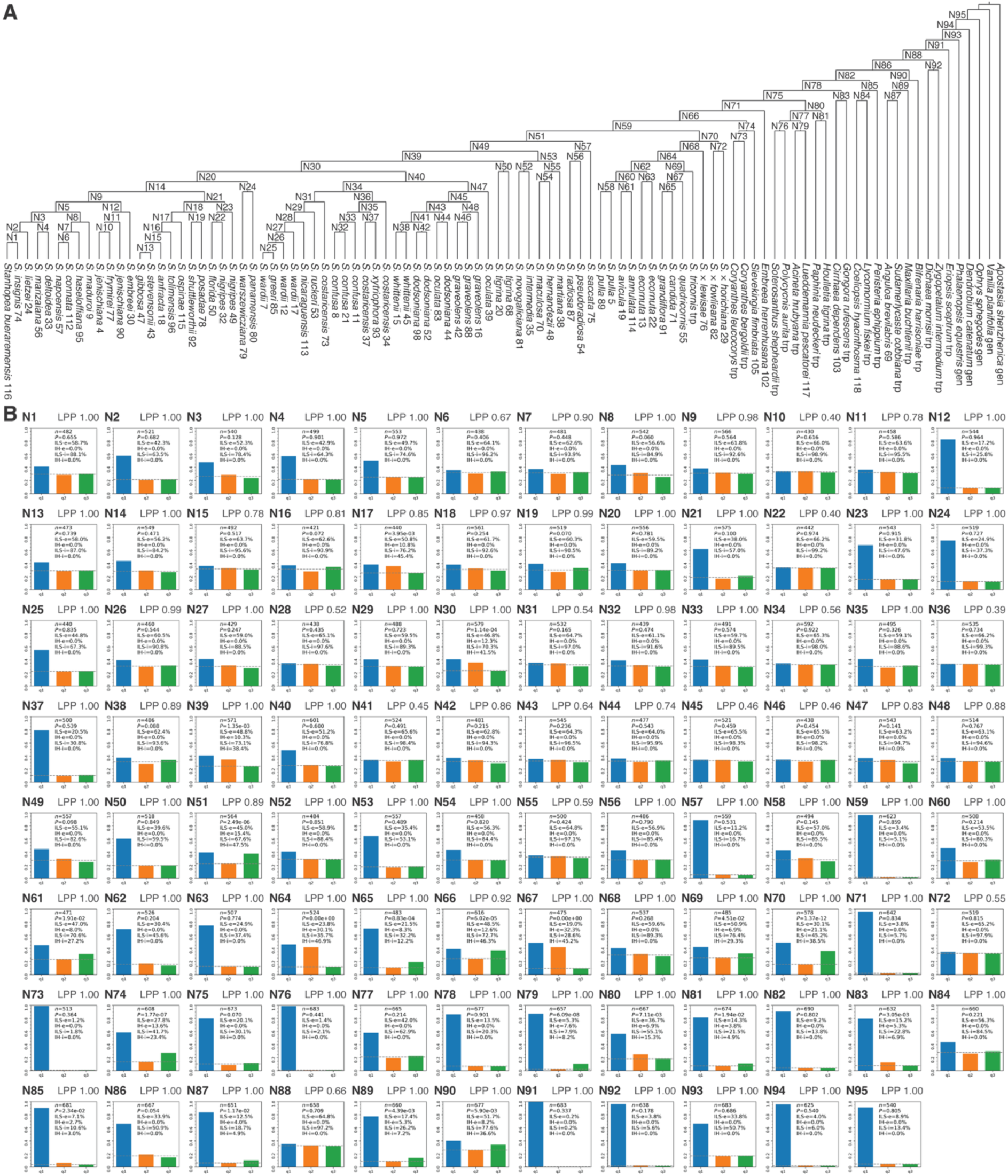
Phytop analysis of the wASTRAL species tree inferred from the full *Stanhopea* dataset. **A.** Reference cladogram with nodes numbered N1–N95 to match the panels in B. Tip labels give the taxon name and sample identifier, where available. The labels ‘trp’ and ‘gen’ denote transcriptome data from Zhang et al. (2023) and reference-genome data, respectively. **B.** Phytop panels arranged in node order. Each panel gives the local posterior probability (LPP). Blue, orange, and green bars show the relative frequencies of the three quartet topologies (q1, q2, and q3, respectively). Each panel also reports the number of contributing gene trees (*n*), the χ² test *P*-value for equal frequencies of q2 and q3, the indices of incomplete lineage sorting (ILS-i) and introgression/hybridization (IH-i), and their estimated contributions to gene tree discordance (ILS-e and IH-e).

**FIG. S8:**
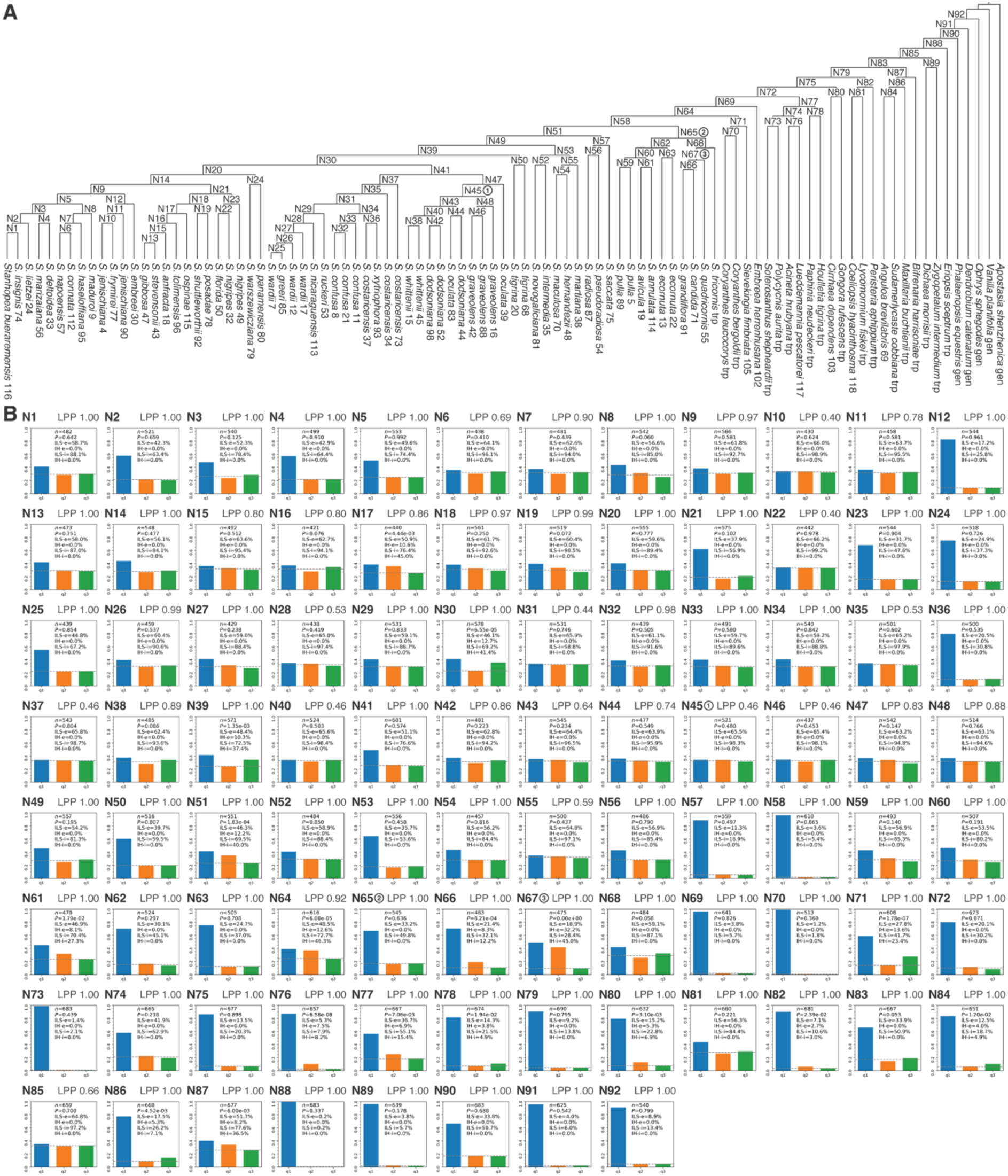
Phytop analysis of the wASTRAL species tree inferred after excluding the putative natural hybrids *Stanhopea* × *fowlieana*, *S.* × *horichiana*, and *S.* × *lewisae*. **A.** Reference cladogram with nodes numbered N1– N92 to match the panels in B. Tip labels give the taxon name and sample identifier, where available. The labels ‘trp’ and ‘gen’ denote transcriptome data from Zhang et al. (2023) and reference-genome data, respectively. **B.** Phytop panels arranged in node order. Each panel gives the local posterior probability (LPP). Blue, orange, and green bars show the relative frequencies of the three quartet topologies (q1, q2, and q3, respectively). Each panel also reports the number of contributing gene trees (*n*), the χ² test *P*-value for equal frequencies of q2 and q3, the indices of incomplete lineage sorting (ILS-i) and introgression/hybridization (IH-i), and their estimated contributions to gene tree discordance (ILS-e and IH-e). Circled numbers 1–3 identify the panels also shown in Fig. 4 (N45, N65, and N67, respectively).

**FIG. S9:**
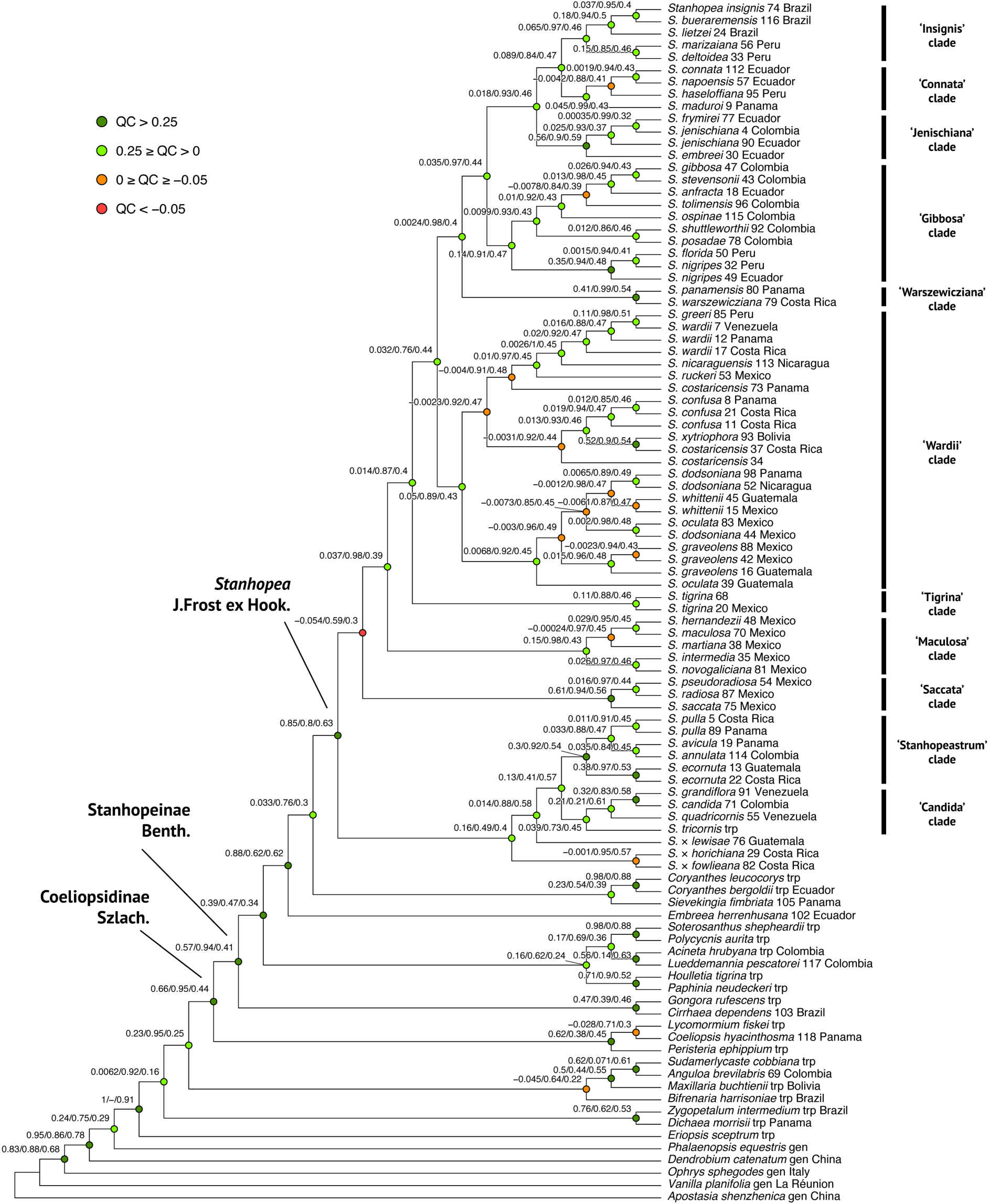
Quartet sampling (QS) analysis on the full wASTRAL tree of *Stanhopea*. Node labels report Quartet concordance (QC)/Quartet differential (QD)/Quartet informativeness (QI). Node circles are colored according to QC values, as defined in the legend. Tip labels comprise the taxon name, sample identifier, and country of origin, where available. The labels ‘trp’ and ‘gen’ denote transcriptome data from Zhang et al. (2023) and reference-genome data, respectively. Bars on the right highlight the eleven clades identified in this study, as in Fig. 3. Labels to the left mark the subtribes Coeliopsidinae and Stanhopeinae and the genus *Stanhopea*.

**FIG. S10:**
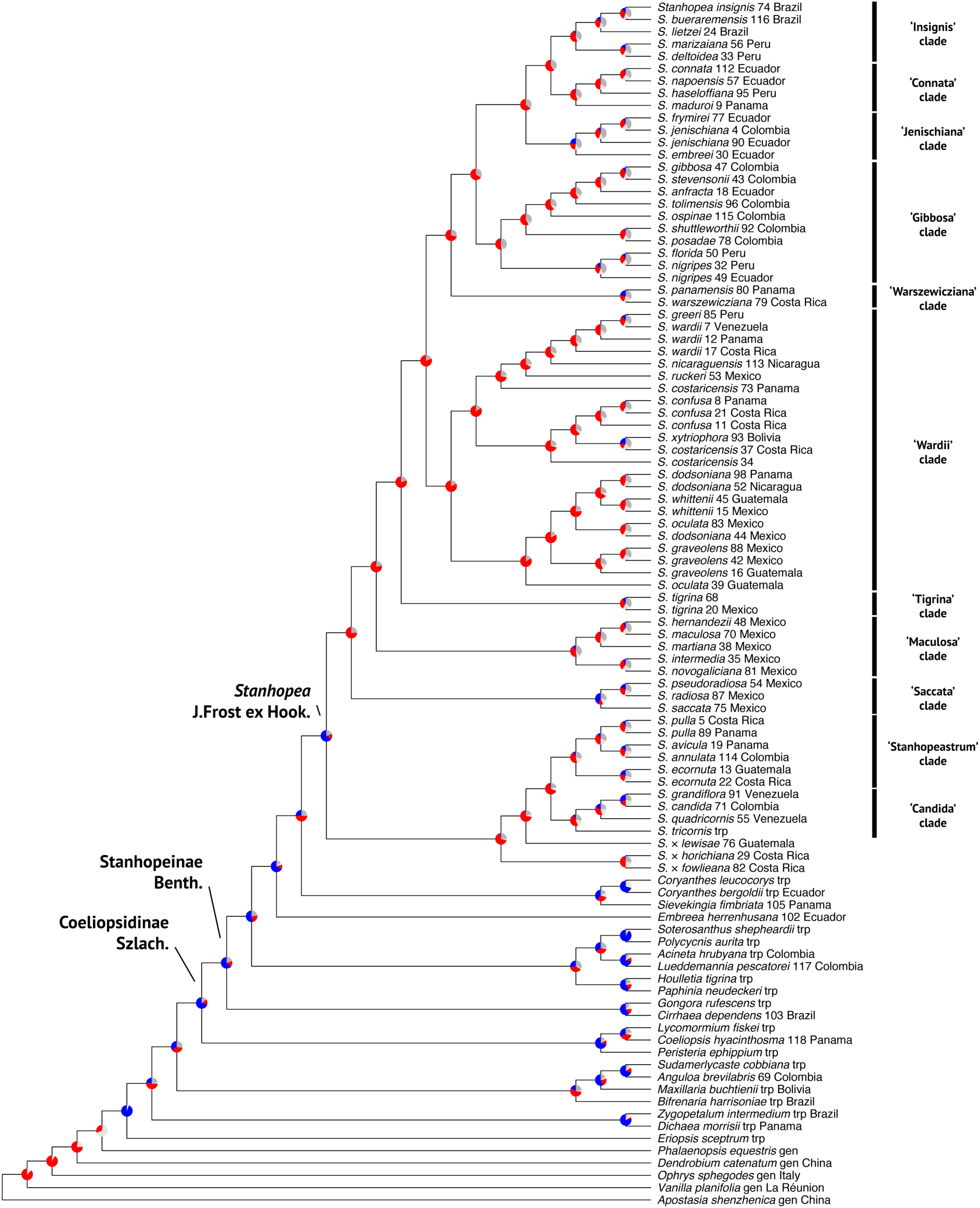
PhyParts analysis on the full wASTRAL tree of *Stanhopea*. Pie charts show proportions of concordant (blue), discordant (red), uninformative (dark gray), and missing (light gray) bipartitions. Tip labels comprise the taxon name, sample identifier, and country of origin, where available. The labels ‘trp’ and ‘gen’ denote transcriptome data from Zhang et al. (2023) and reference-genome data, respectively. Bars on the right highlight the eleven clades identified in this study, as in Fig. 3. Labels to the left mark the subtribes Coeliopsidinae and Stanhopeinae and the genus *Stanhopea*.

**FIG. S11:**
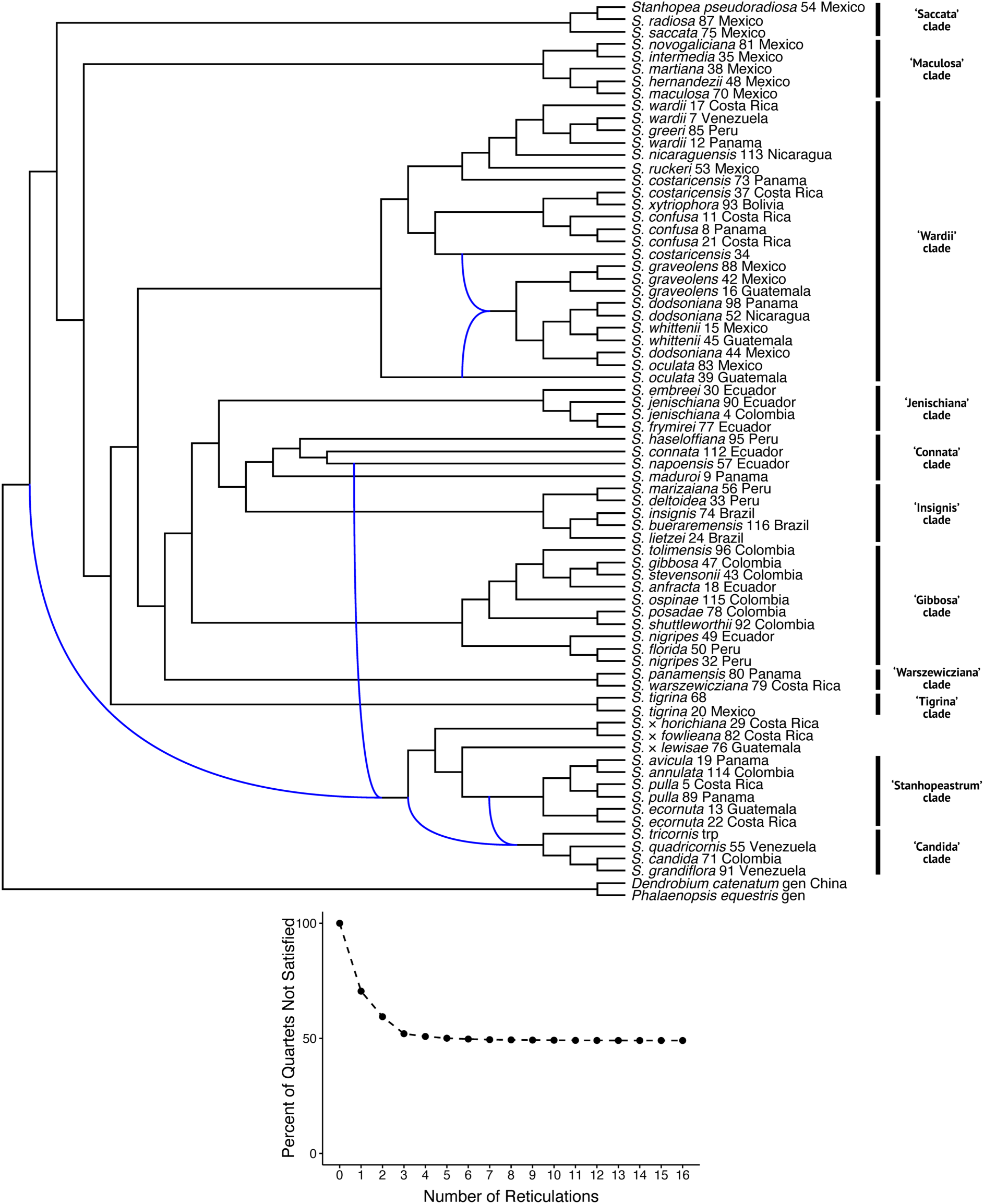
Selected phylogenetic network of *Stanhopea* inferred with CAMUS from 755 nuclear orthologs for the full dataset (including putative natural hybrids *S*. × *fowlieana*, *S*. × *horichiana*, and *S*. × *lewisae*). Blue curved branches indicate three reticulation events. The network was selected based on the plateau in the percentage of unsatisfied quartets (bottom). Tip labels comprise the taxon name, sample identifier, and country of origin, where available. Bars on the right highlight the eleven clades identified in this study, as in Fig. 3.

**FIG. S12:**
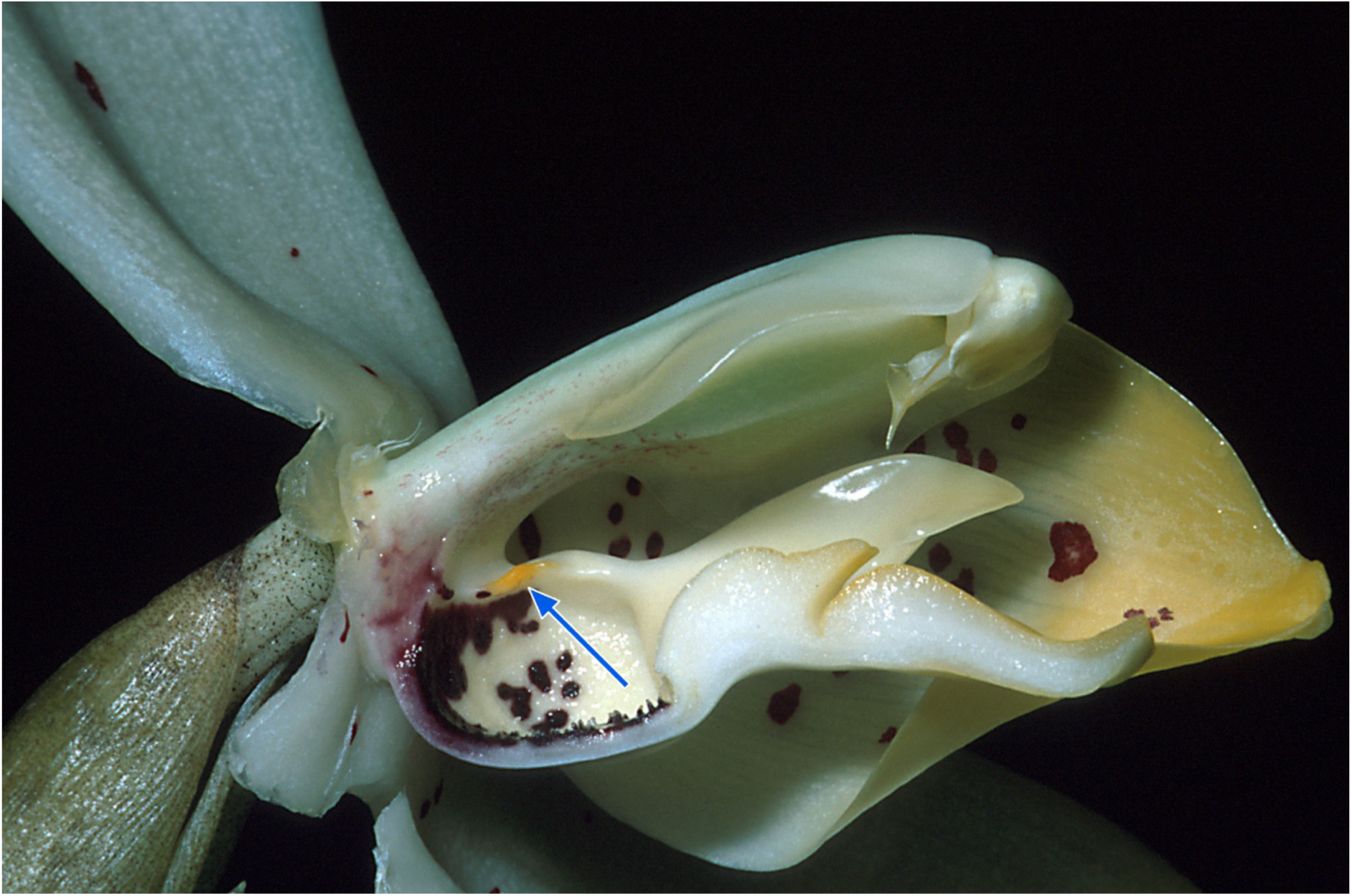
Cross-section through the flower of a Colombian specimen of *Stanhopea tricornis* (Botanical Garden Munich-Nymphenburg [BGM] living collection, accession 1992/3668; voucher J. Babczinsky and G. Gerlach, GG-1245 [M, Bavarian State Collection for Botany (BSM-SNSB)]). The blue arrow highlights a rudimentary hypochile horn. Photo credit: Günter Gerlach.

